# Multi-cohort analysis of gut microbiota in patients with ischaemic stroke reveals independent associations with outcome

**DOI:** 10.64898/2026.12.29.777136

**Authors:** Adam Sorbie, Paula Villatoro González, Miquel Lledós, Julia Castillo González, Bastiaan W. Haak, Kaiyu Xu, Tyler C. Hammond, Ashley Houlden, Willeke F. Westendorp, Diederik van de Beek, Matthijs C. Brouwer, Paul J. Nederkoorn, W. Joost Wiersinga, Yu Liao, Li’an Huang, Xinyi Leng, Jia Yin, Hongwei Zhou, Ai-Ling Lin, Péter Banczerowski, Ádám Dénes, Lorenz Hirt, Israel Fernández Cadenas, Corinne Benakis

## Abstract

Gut microbiota disruption has been associated with ischaemic stroke (IS) and functional outcome, but the reproducibility of these associations across populations and their independence from stroke risk factors remain unclear. To identify consistent microbial signatures of outcome and disentangle stroke-driven from risk-factor-driven microbiome alterations, we performed a multi-cohort meta-analysis of 13 datasets comprising 1288 16S rRNA and 428 shotgun metagenomic (MGX) profiles, using a harmonised computational workflow and machine-learning framework. Using this approach, we identified specific microbial taxa associated with IS functional outcome at 90 days, such as *Eggerthella lenta, Anaerobutyricum hallii* and *Lachnospira eligens*. These associations remained robust after adjustment for age, sex and stroke severity. However, microbiome profiles did not improve outcome prediction beyond established clinical variables. We additionally demonstrate that stroke-associated compositional changes were highly heterogeneous and overlapped with those of major risk factors, particularly ageing. Nevertheless, we show that stroke mediates the strongest impact on microbial composition amongst recorded clinical and demographic variables. Together, this work provides the most comprehensive insight into IS microbiota thus far and identifies potential microbial targets, providing a foundation for future mechanistic studies investigating the contribution of gut microbiota to stroke outcome.

## Introduction

Ischaemic stroke (IS) is a leading cause of mortality and morbidity worldwide, affecting an estimated 8 million people each year, comprising the largest proportion of all incident strokes^1^. The gut microbiota has recently emerged as a potential modulator of IS pathology and recovery and may represent an attractive target for non-invasive therapy. In animal studies, the microbiota has been shown to modulate recovery via multiple mechanisms, and can improve or worsen outcome, depending on microbiome state. Microbial production of deleterious metabolites such as Trimethylamine N-oxide, has been linked to increased severity in mice, while antibiotic-mediated modulation of the microbiota impacts intestinal T-cell polarisation and subsequent outcome^2–4^. Beyond acute outcome, faecal microbiota transplantation from IS patients into triple transgenic Alzheimer’s disease (3xTg-AD) mice accelerated pathology and metabolic dysregulation, suggesting stroke-associated dysbiosis may also contribute to longer-term neurodegenerative vulnerability and post-stroke dementia^5^.

Initial surveys of the microbiome in stroke patients reported inconsistent associations; however, recent studies are converging on several consistent findings and beginning to link human associations with mechanistic data from animal studies^6–9^. A depletion of obligately anaerobic short-chain fatty acid (SCFA)-producing bacteria has been repeatedly observed, and murine studies indicate supplementation with SCFA or SCFA-producing bacteria can improve recovery^6,10–12^. Moreover, lower SCFA levels have been linked to higher modified Rankin Scale (mRS) scores in patients^13^. Increasing stroke severity has been associated with enhanced dysbiosis, particularly an expansion of facultative anaerobes such as Enterobacteriaceae. Xu *et al* demonstrated nitrate-mediated expansion of Enterobacteriaceae post-stroke worsened outcome in an animal model, and identified a similar bloom in stroke patients during the acute and subacute phases^7^. Similarly, work from our laboratory recently uncovered a mechanistic role for the tryptophan-derived microbial metabolite indole, produced by Enterobacteriaceae member *E. coli*, in modulating IS outcome in a murine model of stroke.

Identification of a consistent IS microbiome signature in patients is particularly challenging due to the complex mix of host factors typically present. IS is predominantly a disease of the elderly, and patients frequently present with one or more comorbid conditions. Risk factors for stroke can be split into modifiable, such as hypertension, diabetes, obesity or dyslipidaemia and non-modifiable, such as ageing and male sex^14^. Notably, these risk factors independently impact microbiome composition, making disentangling IS-driven alterations and risk factor-driven alterations difficult^15–19^. Ageing microbiomes for example, are characterised by a loss of taxa, such as *Prevotella* and *Faecalibacterium*, and gain of putative pathobionts, like *Eggerthella* and Enterobacteriaceae^20,21^. Notably, many of these taxa have been observed to be altered after stroke, as well as in other cardiometabolic diseases^22,23^. We observed increased abundance of *E. coli* in patients with stroke risk factors, suggesting the link between *E. coli* and stroke may, in part, be explained by other factors ^24^. Importantly, few IS microbiota studies have taken the impact of comorbidities or other microbiome relevant covariates into account, thus, it remains unclear if IS itself drives the observed shifts in patients, or whether a “dysbiotic” microbiome is already present prior to disease onset. The association between the microbiome and IS has been known for over a decade, however mechanistic targets or defined microbial interventions remain elusive. The goal of this study is thus to harmonise disparate IS microbiota datasets and identify consistent microbial signatures, associated with stroke and stroke outcome, facilitating future mechanistic studies. Secondly, we aim to disentangle IS-associated changes in the microbiome from those associated with ageing and stroke risk factors.

Here, we present a comprehensive analysis of microbiota alterations in IS patients representing the largest harmonised meta-analysis to date (16S rRNA n=1288, Shotgun metagenomics=428). Importantly, we show that IS is associated with heterogenous changes in microbiome structure and composition, however these alterations partially overlapped with those of stroke-risk factors such as ageing. Despite this, we demonstrate IS still has an independent effect on the microbiome and identify cross-cohort microbial signatures of outcome. Adjusting for key covariates, we both confirm previously reported microbe–outcome associations and identify novel taxa, including *Eubacterium ventriosum* and *Lachnospira eligens*, as independently associated with stroke outcome. To advance mechanistic research in the stroke microbiome field, we also provide a public resource hosting the results of our meta-analysis (https://adamsorbie.shinyapps.io/stroke-microbiota/), to enable user-friendly access and help other researchers prioritise targets for mechanistic validation.

## Results

### Included stroke-microbiota studies and overview of datasets

To investigate whether microbial alterations associated with IS are consistent across cohorts, we collated human stroke-microbiota studies, focusing on samples collected in the acute phase (< 1 week after stroke), as data collected outside of this phase are currently sparse. Our search methodology identified a total of 343 search results. To be included for analysis we required a minimum of accessible (either public or through contact with study authors) 16S rRNA or Shotgun metagenomic data from IS patients, and linked metadata on age, sex and group (e.g. stroke or control), as well as detailed methods on sample type, sequencing method, hypervariable region and primers (Table 1). Other metadata, such as the presence of comorbidities (e.g. hypertension, diabetes), National Institutes of Health Stroke Scale (NIHSS), modified Rankin Scale (mRS), were used when recorded but were not uniformly available across all studies (Supplementary table 1). These inclusion criteria yielded 12 studies. We additionally included one unpublished study and a further dataset, generated as part of this study (Fig. 1a). Data derived from Lledós *et al* 2023 and Lledós *et al* 2025 were received as a single dataset, effectively yielding a total of 13 datasets for meta-analysis^8,9^. Included studies varied technically, in terms of sample type, DNA extraction, platform, method and hypervariable region/primers; however, certain variables were remarkably consistent. The majority of samples were derived from stool; however, several obtained samples via rectal swabs. DNA extraction method also showed limited variability, with most studies employing mechanical extraction methods. Within 16S datasets, only the overlapping regions V4 and V3-4 were utilised and all studies, including MGX, were sequenced on Illumina machines (Fig.1b).

**Fig. 1.**
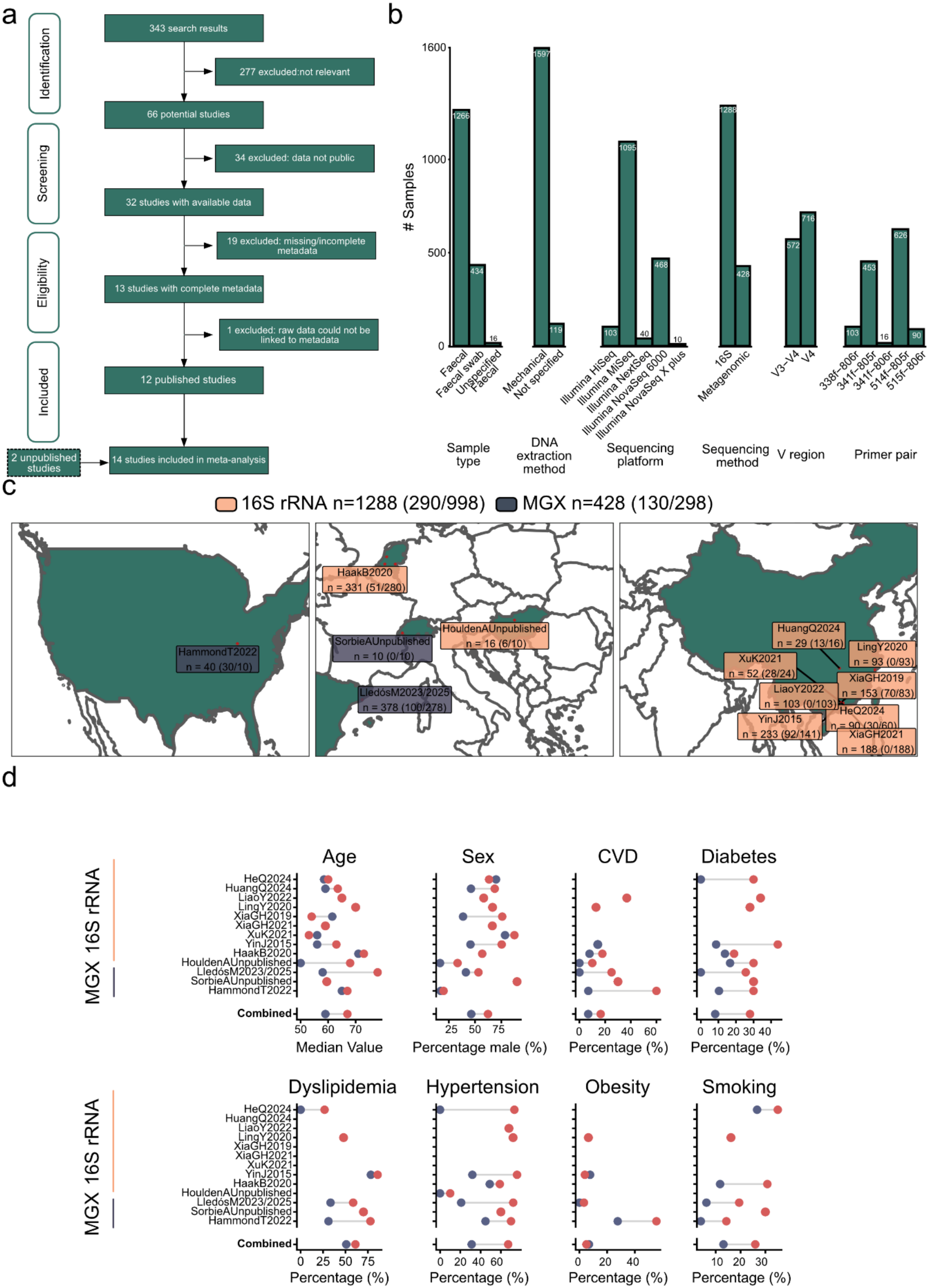
Overview of included studies. **a,** Exclusion criteria of stroke-microbiota studies. Animal and other non-relevant studies, and those missing available data or metadata were excluded. **b,** Sample breakdown by sample type, DNA extraction method, sequencing platform, sequencing method, hypervariable region and primer pair, respectively. **c,** Map of included stroke-microbiota studies. 16S studies included in the current analysis are shown in orange, and MGX in purple, with annotations denoting study location and sample size (control/stroke). Total sample size: 421 controls, 1295 stroke patients. **d,** Mean age and percentage of patients with stroke risk factors (where measured) across each included study.

**Table 1.** Study accessions and methods.

| Study | Accession | Data type | Sequencing method | Primers | Hypervariable region | Sample collection time |
|---|---|---|---|---|---|---|
| HaakB2020<sup>6</sup> | Personal communication | 16S | Illumina MiSeq PE 2x251bp | 341f,805r | V3-V4 | <24h |
| HeQ2024<sup>37</sup> | PRJNA1112525 | 16S | Illumina NovaSeq 6000 PE | 515f,806r | V4 | <48h |
| HouldenAUnpublished | Personal communication | 16S | Illumina MiSeq PE 2 x 301bp | 341f,806r | V3-V4 | 24-72h |
| HuangQ2024<sup>67</sup> | PRJNA783129 | 16S | Illumina MiSeq PE 2x 250bp | 341f,806r | V3–V4 | <48h |
| LiaoY2022<sup>76</sup> | PRJNA764274 | 16S | Illumina MiSeq PE 2x250bp | 338f,806r | V3-V4 | <24h |
| LingY2020<sup>45</sup> | PRJNA588869 | 16S | Illumina MiSeq PE 2 x 301bp | 341f,805r | V3-V4 | <1w |
| XiaGH2019<sup>33</sup> | PRJNA734855 | 16S | Illumina HiSeq PE 2x221bp | 514f,805r | V4 | <48h |
| XiaGH2021<sup>77</sup> | PRJNA746092 | 16S | Illumina HiSeq PE 2x220bp | 514f,805r | V4 | <48h |
| XuK2021<sup>7</sup> | PRJEB38504 | 16S | Illumina MiSeq PE 2x221bp | 514f,805r | V4 | <96h |
| YinJ2015<sup>32</sup> | PRJEB9365 | 16S | Illumina MiSeq PE 2x151bp | 514f,805r | V4 | <48h |
| Hammond2022<sup>63</sup> | Personal communication | MGX | Illumina NextSeq/HiSeq PE | N/A | N/A | <1w |
| LledósM2023/2025<sup>8,9</sup> | PRJEB112493<sup>24</sup> | MGX | Illumina NovaSeq 6000 PE | N/A | N/A | <24h |
| SorbieAUnpublished | Generated by this study | MGX | Illumina NovaSeq X plus 2x150bp | N/A | N/A | <1w |

A total of 1716 samples, across three continents and six countries, were included for analysis, comprising ten 16S rRNA sequencing datasets (16S; n=1288) and three shotgun metagenomic (MGX; n=428). Of these 13 datasets, nine had data from both IS patients and controls, and 4 included only IS patients (Fig.1c). To facilitate meta-analysis and cross-study comparison, all datasets were processed uniformly; 16S datasets were processed using a DADA2-based pipeline^25,26^, while MGX datasets were processed using bioBakery tools^27^ (Supplementary Fig. 1a). Detailed methods regarding data processing are outlined in the “Methods” section. Post-processing read counts varied widely amongst 16S studies, but not between conditions. Similarly, MGX sequencing depth (median read depth: 71.81 million reads) was also variable, but considerably less so than 16S (Supplementary Fig. 1b). Analysis of dominant features (percentage of most abundant taxa shared between at least 50% of studies), however, indicated datasets were broadly comparable, with the majority of studies sharing 75% or more dominant taxa (Supplementary Fig. 1c). To further facilitate comparison, we performed batch correction of combined 16S and combined MGX datasets, respectively using the R package MMUPHin^28^. Post-batch correction, Adonis R^2^ values for study were lower than pre-batch correction, indicating batch-correction partially mitigated the impact of study on variance (Supplementary Fig. 1d and e).

Included cohorts spanned markedly different populations with heterogenous characteristics and distribution of risk factors (Supplementary table 1). Expectedly, prevalence differed widely between cases and controls. Median age ranged from approximately 50 to 75 years across studies and IS patients were older than controls in the majority of cohorts, although the size of this gap was variable. Prevalence of cardiometabolic risk factors likewise differed, with, for example, diabetes prevalence ranging from close to 0% in controls, to over 40% in stroke patients (Fig. 1d). Despite this heterogeneity, mean values in the combined cohort, broadly aligned with previously reported risk factor prevalence in Chinese, European and North American patient cohorts^29–31^.

### Stroke is associated with heterogenous shifts in community composition

Previous studies examining the microbiota in IS have frequently demonstrated altered alpha or beta-diversity using various metrics; however, it remains unclear whether observed changes are consistent in terms of magnitude and directionality. We first compared alpha-diversity between stroke patients and controls within each of the 9 studies where both cases and controls were available, using three metrics: Richness, Shannon diversity (presented here as Shannon Effective) and Inverse Simpson measuring observed taxa, the combination of richness and evenness and dominant taxa respectively, and representing the most commonly used measures of alpha-diversity amongst published IS microbiota studies. Differences between groups for both 16S and MGX broadly recapitulated published findings of each respective study but overall did not show a consistent direction and effect size across studies (Fig. 2a, Supplementary Fig. 2a, and c). Pooled analysis using random-effects meta-analysis indicated no metrics were significantly altered in either direction in 16S and MGX studies, with most metrics displaying high heterogeneity (I^2^ statistic >50%) between studies (Fig. 2b). To test for alterations in microbial composition after stroke, we next examined various beta-diversity metrics, testing compositional (Aitchison), phylogenetic (UniFrac, Weighted UniFrac and Generalized UniFrac) and abundance-based (Bray-Curtis) beta-diversity metrics. Significant differences between stroke and control were observed in 8/9 case-control studies and across different metrics, with stroke explaining a median of 5% variance in microbiome composition (Fig. 2c). Analysis of combined batch-corrected genus-level 16S data and species-level MGX data, using principal coordinate analysis on Bray-Curtis distances indicated a moderate separation between IS samples and controls. Permutational multivariate analysis of variance (PERMANOVA) revealed that in the combined datasets, stroke explains ∼2% of variance in microbiome composition (Fig. 2d and e). Taken together, these data indicate that while IS has no consistent effect on alpha-diversity, it is consistently associated with a shift in microbiota composition.

**Fig. 2.**
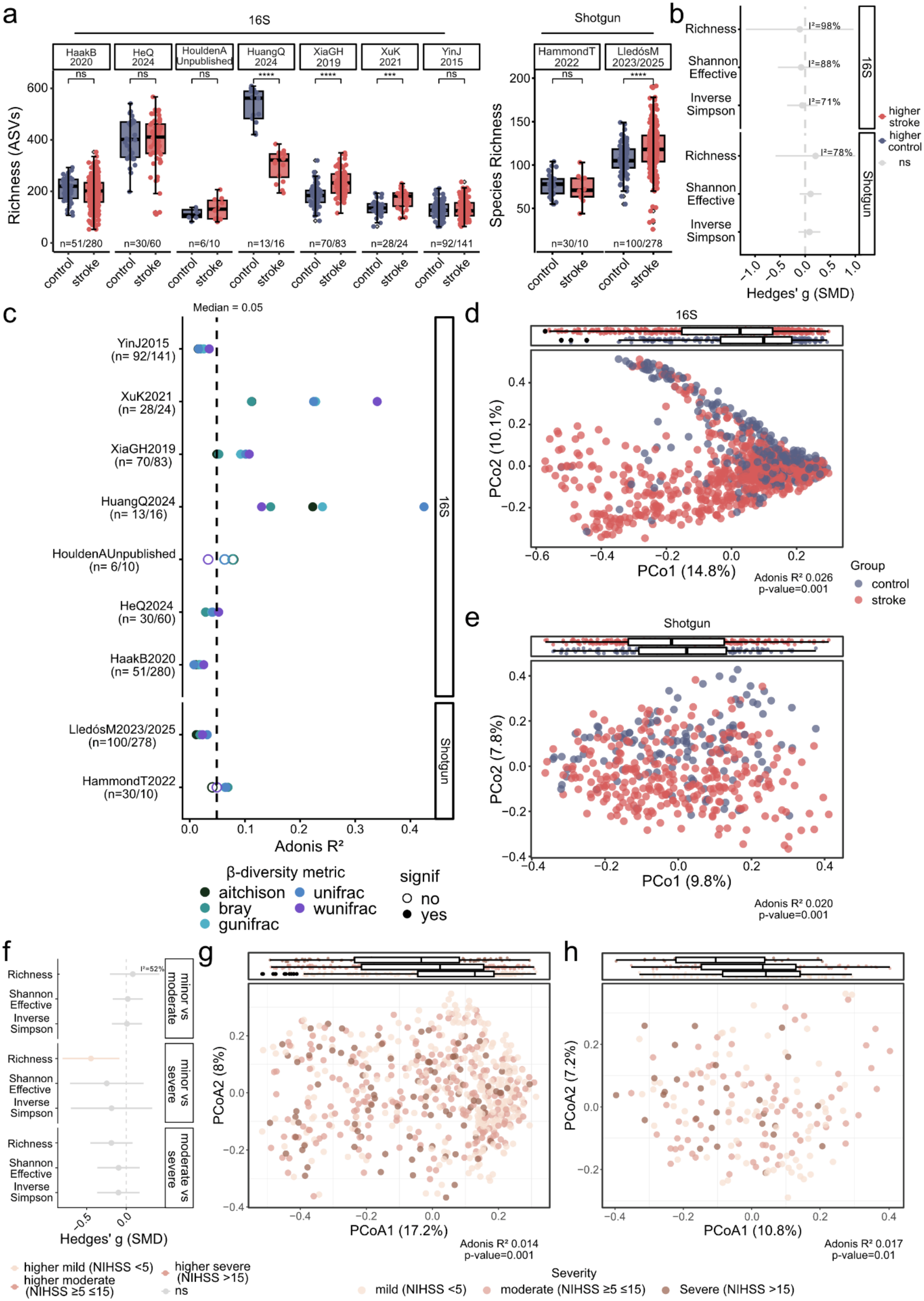
Stroke is consistently associated with dysbiosis, independent of severity. **a,** Boxplots of ASV (left) and Species (right) richness across case-control stroke microbiota studies. Significant differences between cases and controls were determined using unpaired Wilcoxon tests (p-value: * = p < 0.05, ** = p < 0.01, *** = p < 0.001). **b,** Pooled analysis of alpha-diversity (random-effects meta-analysis) metrics. Points are coloured when FDR-adjusted p-value <0.05, according to enrichment (higher control=blue, higher stroke=pink). I^2^ values measuring heterogeneity are shown if ≥ 50%. **c,** PERMANOVA test and Adonis R2 (explained variance) of various beta-diversity metrics across each study. Points are filled when adjusted p-value <0.05. **d,** Principal coordinate analysis (PCoA) on Bray-Curtis distances, comparing stroke and control samples in 16S and **e,** MGX samples. Boxplots depict separation between samples on the first principal coordinate (PCoA1). Significant differences between groups were detected using PERMANOVA. **f,** Pooled analysis of alpha-diversity (random-effects meta-analysis) metrics, stratified by severity. Points are coloured when FDR-adjusted p-value <0.05, according to enrichment (higher mild (NIHSS <5) =light pink, higher moderate (NIHSS *≥*5 ≤15) =dark pink), higher severe (NIHSS >15) =brown.) I^2^ values measuring heterogeneity are shown if ≥ 50%. **g,** Principal coordinate analysis (PCoA) on Bray-Curtis distances, comparing severity levels in 16S and **h,** MGX samples. Boxplots depict separation between samples on the first principal coordinate (PCoA1). Significant differences between groups were detected using PERMANOVA.

### Stroke severity is associated with moderate shifts in microbiota composition

A greater degree of dysbiosis has been reported in patients with more severe strokes, which may suggest microbiota alterations scale with the severity of the ischaemic event^32–34^. To investigate whether this relationship is consistent across studies, we examined alpha and beta diversity, comparing varying degrees of severity, based on the NIH stroke scale (NIHSS) at admission, in studies where this information was available (Table 2). Patients were grouped into mild (NIHSS <5), moderate (NIHSS ≥5 & ≤15) and severe (NIHSS >15)^35,36^. Pooled analysis of alpha diversity metrics suggested patients with a severe stroke have a reduced Richness compared to mild stroke, however no other metrics were significant. Shannon Effective and Inverse Simpson showed a decreased trend but were not significant in the random effects model, in any comparison (Fig. 2f). Per-study analysis of alpha diversity however did not support significant differences between mild, moderate and severe stroke patients across studies and metrics, with the exception of a significantly lower Inverse Simpson diversity in severe stroke patients compared to moderate in He et al^37^ (Supplementary Fig. 2b). Similarly, per-study analysis of MGX datasets also did not reveal any differences between severity levels (Supplementary Fig. 2d). Combined analysis of beta diversity using Bray-Curtis distance, revealed a weak separation of samples according to stroke severity, in both 16S and MGX data, with severity explaining <2% of variance (Fig. 2g and h). When analysing the effect of stroke severity per-study however, no significant differences were detected across any metric (Supplementary Fig. 2e). These data indicate stroke severity has at most a modest impact on gut microbiota composition, and do not support a link between increasing stroke severity and enhanced dysbiosis.

### Microbial profiles accurately discriminate stroke from controls

Having established that stroke is consistently associated with a shift in microbiota composition -largely independent of stroke severity -we next set out to examine which taxa drive these differences and whether there is a reproducible microbial signature of IS, adjusting for potentially confounding variables. We first examined whether microbial features could distinguish stroke patients from controls, using a machine-learning approach, testing both taxonomic and functional data across individual studies as well as combined datasets. Analyses were conducted using the R package SIAMCAT^38^. Dataset filtering parameters and model selection were determined by testing all available models (Random Forest, Elastic Net, Lasso regression, Ridge regression and L1-regularized lasso and Ridge regression) across a set of prevalence thresholds, ranging from 5-30% prevalence. In general, performance of different models and prevalence thresholds varied substantially based on area under the curve (AUCROC), with Random Forest models, achieving the highest performance on 16S and Ridge regression yielding the best performing models on MGX data. Models trained on datasets retaining taxa present in ≥30% and ≥5% of samples achieved the highest AUCROC for 16S, and MGX datasets respectively, however for the majority of models tested dataset filtering only had a mild impact on AUCROC (Supplementary Fig. 3a). For the sake of comparability, all subsequent analyses were conducted using random forest models for both 16S and MGX data. We trained random forest models to predict IS based on microbial features. All datasets with a sample size greater than 50 samples were trained using 5-fold cross-validation with 5 rounds of resampling, those with fewer than 50 samples were trained using leave-one-out cross-validation (LOOCV). In general, classifiers were able to distinguish between stroke and control microbiome profiles with high accuracy, with MGX data tending to perform better. Within MGX profiles, classification performance was comparable across taxonomic and functional (EC, MetaCyc pathways) profiles (Fig. 3a). Despite the class imbalance (16S 614 stroke patients, 290 controls, MGX 288 stroke patients, 130 controls), models broadly correctly classified both stroke and control samples, particularly in MGX data, however, false positive rates were high, ranging from >50% in genus-level 16S data, to 33% in MGX pathway data, indicating potential overlap between certain control samples and stroke (Fig. 3b). To examine whether microbial signatures are transferable between cohorts, we performed cross-study validation, additionally employing a leave-one-study-out (LOSO) cross-validation approach, which has been recently shown to improve model accuracy across studies^39^. Cross-cohort performance was highly variable in 16S data, ranging from an AUC of 0.28–0.98, and markedly lower than within cohort, which ranged from 0.65-0.97. LOSO partially improved generalisation to held-out studies with 4/7 achieving an AUC ≥0.7. MGX signatures transferred more consistently than 16S with both approaches, although this comparison was limited to two studies (Fig. 3c). Together, these results indicate that gut microbial profiles distinguish IS patients from controls with high accuracy within cohorts, but that genus-level 16S signatures show inconsistent generalisation between cohorts, whereas higher-resolution species-level MGX signatures may improve cross-study portability.

**Fig. 3.**
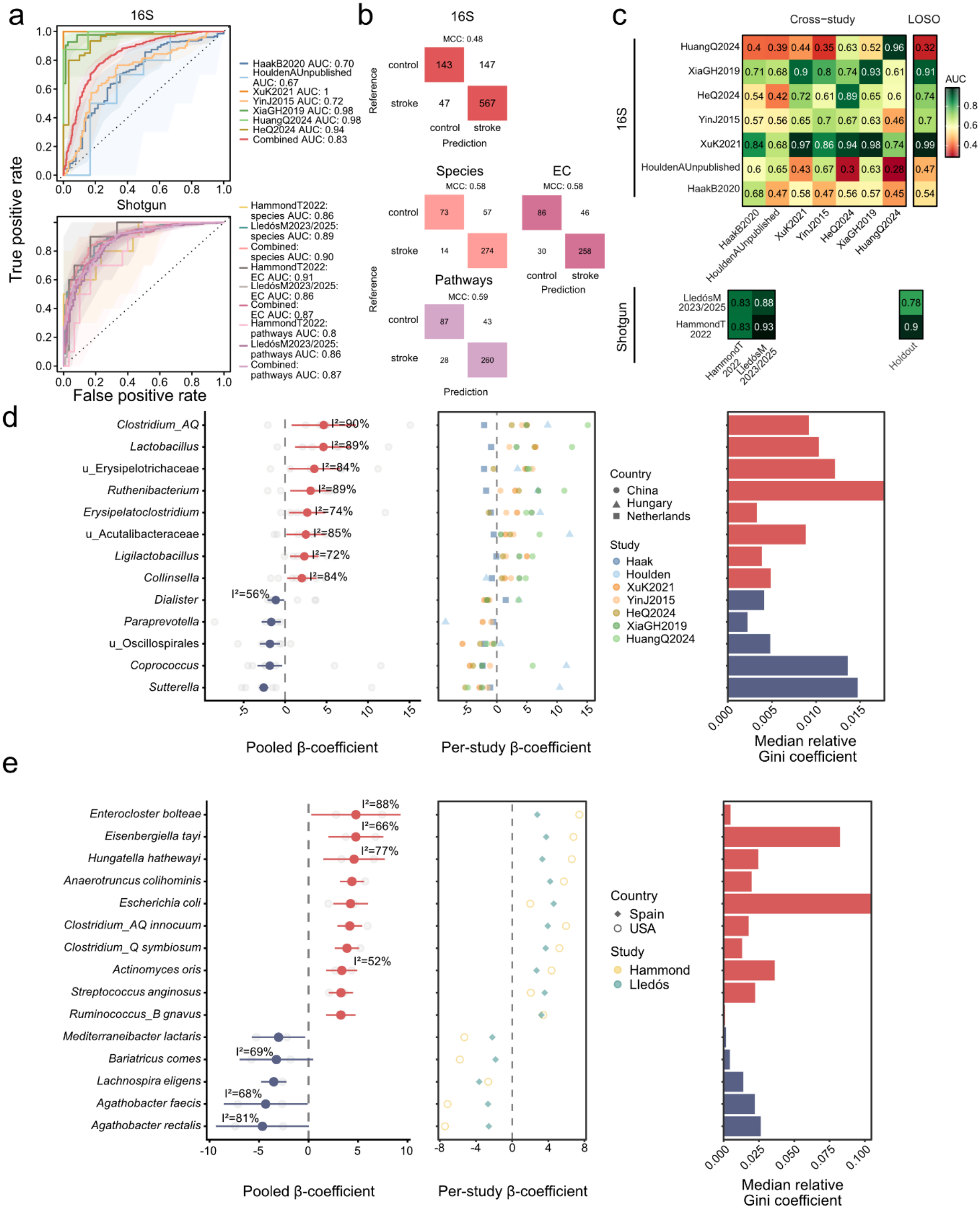
Pooled analysis identifies cross-cohort microbial signatures of stroke. **a,** Receiver operator curves (ROC) depicting classification accuracy for random-forest models: per-study and combined for 16S (top) and MGX (bottom). ROC colour indicates dataset, with AUC bottom right. **b,** Confusion matrices for models trained on the combined 16S (top) and MGX (taxonomic and functional profiles; bottom) datasets. Matthews correlation coefficient (MCC) is shown above each matrix and denotes the Pearson correlation between true and predicted labels. **c,** Heatmap of cross-study and leave-one-study out mean AUC values. **d,** Taxa significantly (limited to top 15 ranked by effect size, q <0.25) associated with stroke across 16S and **e,** MGX studies. Left panels depict forest plots of pooled estimates for control-enriched taxa (blue) and stroke-enriched (pink). Bars indicate 95% confidence intervals. I^2^ values measuring heterogeneity are shown if ≥ 50%. Middle panel depicts per-study coefficients calculated using MaAsLin2, with colour representing study, and shape study country. Right panel depicts median relative Gini coefficients for each taxon derived from combined Random Forest models.

### Identification of microbial signatures of stroke

Next, to determine whether there are taxa consistently altered in stroke, we pooled effect sizes for each study, generated using MaAsLin2 on CLR-transformed datasets (see methods for detailed description of data filtering, normalisation and modelling)^40^. Individual models were adjusted for age and sex – the only variables recorded in all studies -before being pooled and meta-analysed using random effects meta-analysis. We found a strong depletion of butyrate-producing taxa, such as *Coprococcus* in 16S and *Lachnospira eligens* and *Agathobacter* spp. in MGX data. Taxa from the families Erysipelotrichaceae such as *Clostridium_AQ* and *Clostridium_AQ innocuum*, and Ruminococcaceae members, *Ruthenibacterium* and *Ruminococcus_B gnavus* were enriched in stroke; however, enriched taxa tended to demonstrate higher I^2^ values, indicative of greater heterogeneity between studies (Fig. 3d & e). Interestingly, taxonomic signatures did not demonstrate an obvious country-specific effect, indicating shifts in these specific taxa are consistent across cohorts and geography. Microbial signatures identified using machine-learning also aligned with those from the meta-analysis, suggesting stroke-predictive features are consistent across methods (Fig. 3d, e & Supplementary Fig. 3b). To better understand functional changes occurring after stroke, we also performed a random-effects meta-analysis of MetaCyc pathways in MGX data. Of the 266 pathways significantly associated with stroke (q <0.25; Supplementary table 2), 183 were negatively associated, and were mainly composed of biosynthetic pathways associated with a healthy microbiome, such as vitamin and amino-acid synthesis (PWY-5005 biotin biosynthesis II, PWY-5101 L-isoleucine biosynthesis II, PRPP-PWY superpathway of histidine, purine and pyrimidine biosynthesis), and fermentation (PWY-6590 superpathway of Clostridium acetobutylicum acidogenic fermentation, CENTFERM-PWY pyruvate fermentation to butanoate). The top 40 pathways sorted by effect size were mostly stroke-enriched however, and dominated by alternative metabolic pathways, associated with facultative anaerobes, in line with previously published data^7,24^ (Supplementary Fig. 3c). Meta-analysis coefficient estimates again aligned strongly with machine-learning model coefficients, supporting the robustness of the two independent approaches (Supplementary Fig. 3d).

### Compositional alterations are largely independent of stroke severity

Lastly, we assessed whether the level of stroke severity (NIHSS scale) is robustly associated with taxonomic and functional shifts in the microbiome. 16S datasets were analysed using the pooled random-effects model approach described above, comparing mild (NIHSS <5) to moderate (NIHSS ≥5 & ≤15), mild to severe (NIHSS >15) and moderate to severe. In 16S data, a single significant difference between groups was observed in the mild vs severe comparison, with an increase in the potentially pathogenic genus *Comamonas*, however no further significant differences were observed in any comparison (Supplementary Fig. 3e). As metadata detailing severity level was only available in two MGX studies (LledósM2023/2025: n=378, SorbieAUnpublished: n=9, Supplementary table 1), meta-analysis of pooled effect sizes was not possible; thus, associations between stroke severity level and the microbiota were analysed together in a single, combined dataset. Similarly to 16S datasets, significant differences between severity levels, were mostly restricted to the mild vs severe comparison, however *Blautia hydrogenotrophica* was significantly enriched in moderate samples compared to mild. Differentially abundant species in the moderate vs severe comparison, overlapped substantially with mild vs severe, and were mostly driven by a depletion of Lachnospiraceae (*Dorea_A longicatena*, *Blautia_A obeum*) and Ruminococcaceae (*Ruminococcus_E bromii*) families. Severe samples were enriched in several *Clostridium* species as well as *Methanosphaera stadtmanae* (Supplementary Fig. 3f). Together, these results demonstrate IS is associated with reproducible shifts in gut microbiota composition, with multiple taxa altered in the same direction across cohorts from different geographical regions, although effect sizes varied considerably between studies. In contrast, differences between severity levels were limited and mostly confined to the mild vs severe stroke comparison, indicating stroke-associated alterations in individual taxa are largely independent of stroke severity.

### Stroke-associated shifts in the microbiome overlap with common risk factors

Stroke patients are typically elderly and present with one or more comorbidities. Modifiable risk factors for stroke such as diabetes and hypertension are themselves associated with an altered microbiome; thus, it remains unclear whether the observed changes in microbiome composition post-stroke are due to stroke itself or due to pre-existing factors^15–17,41,42^. To address this, we assessed to what extent stroke-associated microbial shifts overlap with those of common stroke risk factors. We performed PERMANOVA on Bray-Curtis dissimilarities per study and in the combined datasets for each variable of interest, blocking for study where possible. Several risk factors, including non-modifiable factors like age and modifiable factors like hypertension and diabetes, explained a significant proportion of variance in multiple studies (Fig. 4a). The non-redundant contribution of stroke to variance in microbiota composition was additionally tested using adjusted PERMANOVA models, with the set of variables common to all case-control studies, excluding any samples where this information was missing (*study + sex + age + class*, 16S n=898, MGX n= 416) and an extended set, including important stroke risk factors (*study + sex + diabetes + hypertension + age + class*, 16S n=658; *study + sex + diabetes + hypertension + smoker + cardiovascular disease + age + class* MGX n=191). After accounting for technical variance, stroke still explained the highest percentage of variance, in the complete (16S: 1.2%, MGX: 1.4%) and extended set (16S: 0.8%, MGX: 1.3%), however age also explained a significant proportion of variance (common: 16S: 0.34%, MGX: 1.2%; extended: 0.54%, MGX: 0.9%) in both variable sets (Fig 4b. & Supplementary Fig. 4a). We next validated these findings employing a similar machine-learning approach to that described in Vujkovic-Civin *et al*^43^. Key stroke risk factors which were significantly associated with microbiome composition in at least one study (Fig. 4a) and have been previously linked to an altered microbiome were selected for further analysis^15–18^. Risk-factors (ageing: <65 & ≥65; sex: M vs F; obesity: yes, no; diabetes: yes, no; hypertension: yes, no) were dichotomised where necessary, and random forest models were trained to discriminate between samples with and without each risk factor. In all cases, stroke could be predicted with a higher AUC than risk factors, further supporting stroke as the dominant factor affecting the microbiota. Nevertheless, ageing also appeared to have a strong effect and was the only other tested variable besides stroke with a consistent AUC and precision-recall >0.7 (Fig. 4c and Supplementary Fig. 4b). Importantly, the superior performance of stroke classifiers does not necessarily indicate that discriminatory microbial features are attributable to stroke itself. Given that stroke patients frequently present with multiple comorbidities, these classifiers may capture both stroke-associated alterations and microbial variation associated with pre-existing risk factors.

**Fig. 4.**
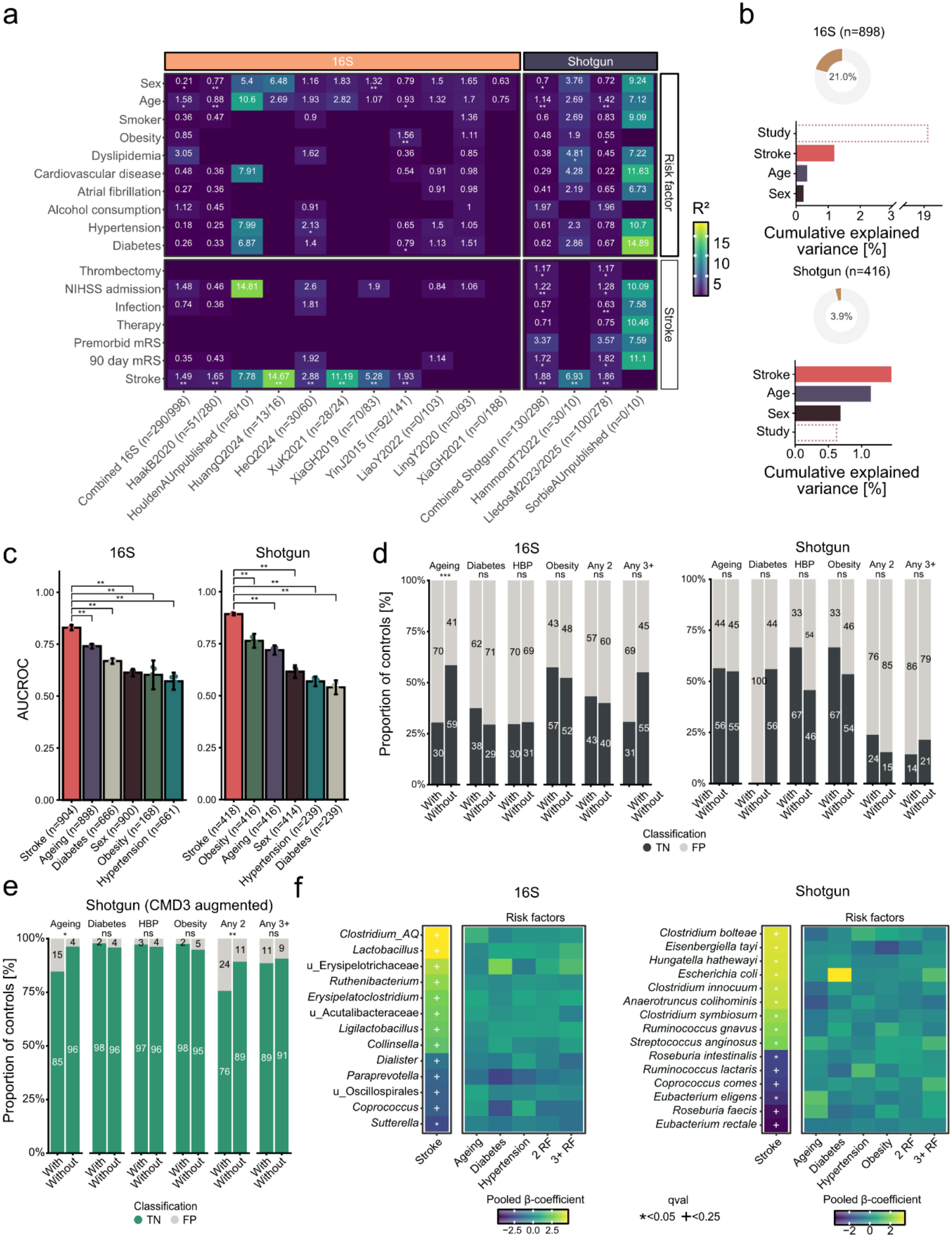
Stroke-associated changes are distinct from confounders. **a,** Heatmap depicting adonis R^2^ values for each variable of interest, per study and in the combined datasets. Values calculated on the combined dataset are blocked for study where appropriate. Empty cells indicate a missing variable in a given dataset. Variables are categorised into risk factors and stroke-relevant variables. Significance was determined using PERMANOVA (p-value: * = p < 0.05, ** = p < 0.01, *** = p < 0.001). **b,** Donut charts indicating percentage of variance explained by the indicated variables. Barplots underneath depict cumulative adonis R^2^ values for 16S and MGX data. Multivariable models were specified as follows: *Bray-Curtis distance ∼ study + sex + age + class*. **c,** Barplots depicting AUCROC, of models trained to discriminate between stroke and controls compared to those trained to discriminate patients with and without various stroke risk factors (ageing, diabetes, hypertension, sex and obesity) in 16S (left) and (right) MGX data. Statistical significance was determined using unpaired Wilcoxon testing, with stroke as the reference. **d,** Stacked bar charts representing the proportion of false positives and true negatives in controls with and without risk factors, misclassified as stroke in 16S (left) and MGX data (right) ***e*,** Stacked bar chart representing the proportion of controls with and without risk factors in MGX data augmented with curatedMetagenomicData datasets derived from similar populations, which were misclassified as stroke. **f,** Heatmap of pooled β-coefficients measuring the strength of association between taxa, stroke and various stroke risk factors in 16S (left) and MGX (right) data.

### Examining overlap between stroke- and risk factor-associated microbial signatures

To investigate this possibility, we next assessed whether control participants with established stroke risk factors were more likely to be misclassified as stroke patients. We reasoned that if stroke-associated microbial signatures partially reflect underlying risk factors, controls harbouring these risk factors should exhibit microbiome profiles that more closely resemble those of stroke patients, resulting in higher false-positive classification rates. We therefore examined false-positive classifications among controls with and without individual or combined risk factors, using a classifier decision threshold of 0.5. We initially focused on age (≥65 years), as this was the only individual risk factor to consistently achieve an AUC >0.7 across both sequencing approaches. At the chosen decision threshold, in 16S data, controls aged ≥65 were significantly more likely to be misclassified as stroke than younger controls (FPR 70% vs 41%), whereas no other risk factor, alone or in combination, significantly increased misclassification rate. In MGX data, no differences were observed for any risk factor, including ageing. This remained stable across classification thresholds up to ∼0.65, indicating the observed increased misclassification is not an artefact of threshold selection (Fig. 4d and Supplementary Fig. 4c). Controls with risk factors were much sparser in MGX data than 16S however, leaving few samples to adequately test this; thus, we augmented MGX data, using datasets from the curatedMetagenomicData (cMD) resource^44^. Included datasets were restricted to adults (>18) from European and North American cohorts, excluding antibiotic treated participants to more closely resemble the MGX stroke datasets. These datasets were further filtered to restrict samples to those with stroke risk factors (≥65 years old, hypertension, diabetes or obesity) or healthy controls, defined as those without any recorded disease. This yielded a dataset with 813 MGX samples, which was subsequently merged with stroke MGX datasets. We trained additional random forest models to discriminate between stroke and controls on the merged data and re-assessed the false-positives, including the cMD samples. Using this approach, 15% of elderly control samples were misclassified as stroke, compared to 4% in non-elderly. Samples possessing a combination of any 2 risk factors were also more likely to be misclassified as stroke, however no other risk factors were significantly different (Fig. 4e). To determine which features overlap between stroke and stroke risk factors, we utilised the same random effects meta-analysis approach described above, calculating per-study effect sizes with MaAsLin2, before pooling and performing meta-analysis with metafor. Each variable ×taxa combination was considered only if present in at least 2 studies. Intriguingly, none of the top 10 stroke-associated taxa, sorted by effect size, were significantly associated with any risk factor, however several did show the same direction of association, such as *E. coli*, which was associated with diabetes but not significantly (Fig. 4f). Beyond the top 10 stroke-associated taxa, we detected 58 significant associations (q < 0.25) between taxa and stroke risk-factors using this approach, including several taxa which have been previously linked to stroke, including Streptococcus and Bifidobacterium spp. (Supplementary table 3)^45,46^. To validate these findings independently, we measured the overlap between taxa associated with stroke and those associated with stroke-risk factors in cMD samples from patients without stroke. Overlap between 16S associations was calculated at genus-level, while MGX was calculated at species level. With the exception of diabetes in 16S data and obesity in MGX, all associations showed minimal overlap (<20%), further supporting the specificity of stroke-associated microbial signatures (Supplementary Fig. 4d). Together, these results support stroke as the dominant driver of gut microbiota alterations in these cohorts and suggest taxa most strongly associated with stroke are not significantly associated with individual risk factors. Despite this, amongst stroke risk factors, ageing was robustly predicted from microbiome profiles and elderly controls were more frequently misclassified as stroke, indicating the aged microbiome shares features with that of stroke patients.

### Microbial features are predictive of stroke outcome

Findings from murine models of stroke implicate the microbiome as a key factor in recovery after stroke, with aged microbiomes associated with enhanced stroke severity and poor functional recovery^2–4,10,24,47,48^. However, it remains unclear whether this occurs in patients and given the complex interaction between the microbiome, stroke and stroke risk factors, a consistent picture of outcome-associated species has not yet been identified. We first proceeded to investigate whether the microbiome is robustly associated with stroke-outcome at 3 months (modified Rankin Scale; mRS), grouping patients into favourable (mRS 0-2) and poor (mRS 3-6) outcomes. Three 16S and two MGX datasets included the necessary information on outcome and relevant covariates to be included for analysis. Initially, to test whether the microbiome is important in stroke outcome in patients, we tested the ability of microbial features to predict outcome and compared their performance to established clinical predictors, in this case age, severity, and sex. Models trained on 16S data only, showed a much lower AUC (0.56) compared to those trained on clinical variables only (0.8). Models trained on clinical variables and microbiome features combined achieved a mean AUC of 0.65, suggesting genus-level 16S features do not predict stroke outcome well, and do not offer any additional utility over established clinical variables. In MGX data, clinical variables alone achieved a similar mean AUC of 0.79, while inclusion of species and pathways led to reduced AUC values of 0.7 and 0.65 respectively. Species and pathways alone, however, could also predict outcome well, with AUC values of 0.74 and 0.7, indicating that higher resolution MGX data may still encode an outcome-specific signal (Fig. 5a).

**Fig. 5.**
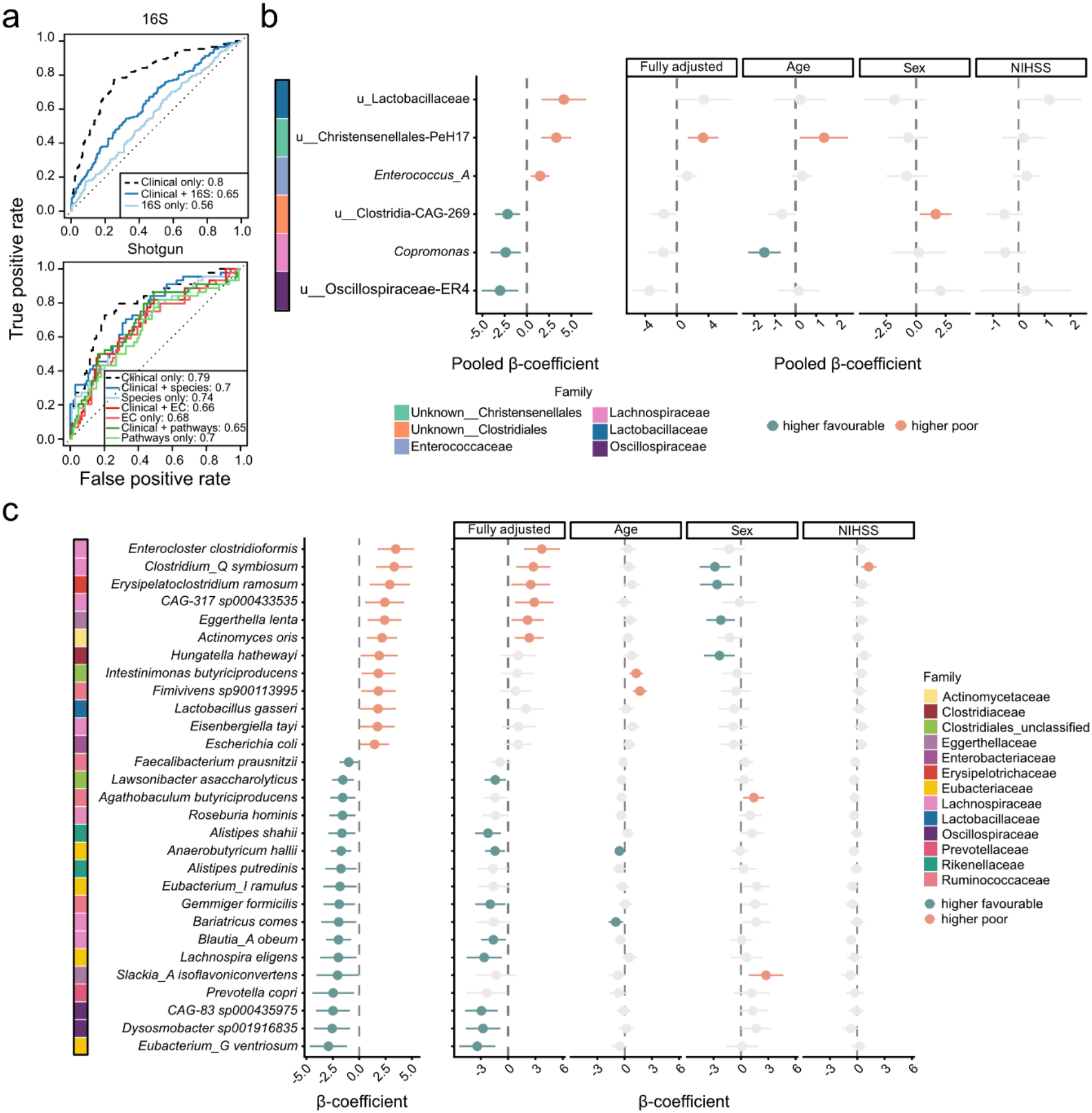
Cross-cohort microbial signatures of stroke outcome. **a,** Receiver operator curves (ROC) depicting classification accuracy for ridge regression models with and without the inclusion of outcome-predictive clinical variables (age, sex and NIHSS score at admission): for 16S (top) and MGX (bottom). ROC colour indicates feature combination, with AUC bottom right. **b,** Taxa significantly (q <0.25) associated with stroke outcome (*90-day* mRS) across 16S and **c,** MGX studies. Left panels depict unadjusted models, right depict fully adjusted and per-covariate coefficients. Coloured bars denote Family-level classification for each taxon.

### Identification of robust microbial markers of stroke outcome

We next aimed to identify taxa consistently associated with stroke outcome across cohorts. 16S datasets were analysed using a pooled random-effects meta-analytic approach. Models unadjusted for covariates identified six taxa consistently associated with stroke outcome across cohorts (q <0.25), with an unknown Lactobacillaceae, an unknown Christensenellales and *Enterococcus* enriched in poor outcome, and an unknown Clostridia, *Copromonas* and an unknown Oscillospiraceae member enriched in favourable outcome. However, the unknown Christensenellales was the only feature remaining significant after adjusting for key clinical predictors of outcome, age, sex and stroke severity (NIHSS) (Fig. 5b). Metadata detailing outcome was only included in the LledósM2023/2025 (n=378) and SorbieAUnpublished (n=9) MGX datasets, which similar to the severity analysis precluded a pooled approach. Associations between stroke outcome and species were therefore again analysed using a combined dataset. Several *Clostridium* and related species as well as various oral-derived taxa such as *Actinomyces oris* and *Lactobacillus gasseri*, were enriched in poor outcome, whereas *Eubacterium ventriosum*, *Lachnospira eligens*, *Blautia obeum*, *Roseburia hominis* and *Faecalibacterium prausnitzii*, obligate anaerobes frequently linked to healthy microbiome states, were associated with a favourable outcome. In the fully adjusted model, approximately 50% of these associations were no longer significant (14/29). Amongst those no longer significant, several have been previously linked to stroke outcome^49,50^, suggesting that these associations may be partly explained by host factors or reflect differences in host characteristics (Fig. 5c). Importantly, while 16S and MGX associations differed at the genus level, several consistencies emerged at the family level, with poor outcome associated with a depletion of Lachnospiraceae and Oscillospiraceae and enrichment of Lactobacillaceae in both data types (Fig. 5b & 5c). To better identify microbial functional changes associated with stroke outcome we also examined MetaCyc pathways using the same approach. Similarly to the pathway alterations between stroke and controls, favourable outcomes were mostly associated with homeostatic, biosynthetic pathways, such as vitamin and amino-acid synthesis (PWY-5004, superpathway of L-citrulline metabolism, POLYAMINSYN3-PWY, superpathway of polyamine biosynthesis II), whereas poor outcomes were associated with pathways characteristic of gut facultative anaerobes, including iron scavenging (ENTBACSYN-PWY, enterobactin biosynthesis) and alternative metabolism (PWY-7446, sulfglycolysis) (Supplementary Fig. 5a & Supplementary table 4). Intriguingly, after adjustment for covariates, almost all pathways (171/172) were no longer significant, with only a single pathway (PWY-5004, superpathway of L-citrulline metabolism), surviving adjustment. Many pathways were, however, associated with age, suggesting at the functional pathway level, outcome-associated alterations are largely explained by other factors than stroke-specific alterations in microbial function. Together, these findings identify microbial signatures associated with functional recovery after ischaemic stroke, with convergent patterns at the bacterial family level despite different sequencing approaches and limited additional predictive value beyond established clinical variables.

## Discussion

Preclinical findings increasingly suggest the gut microbiome may be an attractive target for intervention to modulate stroke outcome. However, specific and robust candidates from patients are lacking. Consequently, the necessary steps required to realise these preclinical results into an actionable treatment have not yet been taken. Given the high number of prominent failures in translating stroke treatments, careful prioritization of targets and consideration of the complex interplay between stroke, the microbiome and other host variables is warranted before investing resources into potential treatments^13^. Here we collated and meta-analysed the largest combined stroke-microbiota cohort to date. We identified cross-cohort microbial signatures of stroke and stroke outcome, adjusting for typical confounders, which were remarkably consistent between countries and cohorts. Furthermore, we provide key results from analysis as a user-friendly, public resource, enabling researchers in the stroke-microbiota field to prioritise and test patient-relevant targets. Importantly, we also comprehensively assessed the contribution of common stroke-risk factors to microbiome alterations, finding in the included cohorts that amongst measured variables, stroke dominates; however, several stroke risk factors, particularly ageing also play a key role in shaping the microbiome of stroke patients.

Previous studies identified several taxa consistently associated with stroke outcome. In particular, reduced abundance of SCFA-producing genera such as *Eubacterium*, *Faecalibacterium* and *Roseburia* along with enrichment of opportunistic, metabolically flexible taxa such as *Enterococcus* and Enterobacteriaceae species has been observed. Thus far, with the exception of *E. coli*, these findings generally lacked specificity at the species level and validation in external cohorts^7,24^. Our results extend these findings, identifying specific microbial features consistently associated with stroke outcome across multiple datasets. Although our findings do not constitute identification of novel mechanisms linking the microbiota to stroke, they nevertheless provide robust potential targets for further exploration. Interestingly, several of the species associated with stroke outcome, such as *Eggerthella lenta*, *Anaerobutyricum hallii* and *Lachnospira eligens* are potentially immunomodulatory and linked to modulation of gut Th17 or Treg populations, both of which may modulate stroke pathology^51,52^. *L. eligens* for example, has been shown to stimulate production of IL-10, a key cytokine in Treg signalling *in vivo* and produces SCFAs such as acetate, which have been mechanistically linked to Treg induction and are associated with improved stroke outcome in preclinical models^10,53,54^. Indeed, reduced acetate levels have also previously been linked to poor functional outcome, in a Chinese cohort of 140 IS patients^13^. While substantial mechanistic work is necessary to validate these associations, these data may indicate that the same immune-mediated mechanisms of neuroprotection demonstrated in preclinical studies, may also occur in patients.

The link between ageing, the microbiota and stroke outcome has been of particular interest recently, however given the clear importance of ageing both as a non-modifiable risk factor for incident stroke and a modifier of stroke outcome, there is a paucity of research in elderly stroke patients on the microbiome. Nevertheless, studies in fMCAO animal models of stroke, indicate aged animals have a worse prognosis after stroke and exhibit enhanced dysbiosis compared to young animals, while faecal microbiota transfer (FMT) from young mice to aged mice improves outcome and vice versa^11,48^. Mirroring our findings in patients, Spychala *et al* have also demonstrated overlap in microbiome changes associated with stroke and those associated with ageing^48^. Pre-clinical studies such as these suggest ageing may increase the neuroinflammatory capacity of the microbiome and support the possibility of targeted removal or enhancement of age-associated microbes to improve stroke outcome. While we demonstrated here an overlap between the microbiome associated with stroke-risk factors -in particular ageing -and that associated with stroke, we found the impact of stroke dominated in the majority of studies. This is somewhat surprising, considering common stroke risk factors like ageing, hypertension, diabetes and obesity, are all independently associated with an altered microbiome, however risk factor associated signals, likely reflect accumulated alterations, induced over a long period of time, whereas stroke may reflect acute changes^15–18,42^. Rapid changes in gastrointestinal function, such as loss of motility, barrier disruption and goblet cell dysfunction have been observed in animal models after stroke^4,7,47,55^. This concerted disruption of intestinal function may therefore induce expansive changes in microbiome composition. In contrast with previous findings, we could only demonstrate a limited impact of stroke severity on microbiome composition. Enhanced dysbiosis with increasing severity, has been observed in several studies, however to our knowledge, this has only been shown in Chinese populations. This effect may, therefore, be cohort specific. In addition, many stroke studies, and by extension this study, typically include few patients with a severe stroke due to the difficulty in sample collection and obtaining consent from patients who are often critically ill.

While we demonstrate a clear impact of stroke on the microbiome, distinct from that of common comorbidities and identify several potentially immunomodulatory species associated with stroke outcome, this study is limited in that we only analysed samples from the acute phase of stroke. To better disentangle risk factor associated changes in the microbiome from stroke-associated, microbiome profiles should ideally be analysed before and after stroke. In practice, this would likely require prohibitively expensive, longitudinal cohorts followed up over decades; however, large-scale biobanks may already possess such samples or sampling of high-risk patients could also represent a more feasible option to better answer this question. We assessed the impact of a large number of variables on the microbiome of stroke patients, however many other potentially important variables were either not measured by included studies or only recorded by a small number. For example, stool moisture content, a proxy for intestinal transit time, has been demonstrated to explain a large proportion of variance in microbiome composition, often greater than that attributed to disease^56,57^. A single study in our meta-analysis recorded the Bristol Stool score, a measure of faecal consistency reflecting moisture content, which was significantly associated with microbiome composition. However, in this case, the explained variance was low and considerably lower than that explained by stroke. Nevertheless, future studies on the stroke microbiota should endeavour to record stool consistency, as well as other microbiota-relevant variables, such as dietary habits and medication^58,59^.

Substantial challenges remain to translate the successful microbiome interventions demonstrated in animal models to the clinic. Inter-individual variability, differences in diet, medication, age and presence of comorbidities, complicate the identification and use of potentially therapeutic microbes as a means to improve stroke outcome^60^. Here, we identify and provide a publicly available resource of stroke associated species, adjusting for measured covariates. We additionally assessed the extent of overlap between stroke-associated microbiome shifts and those of comorbidities, identifying stroke as the strongest single contributor. Together, our study paves the way for future mechanistic studies that may ultimately enable microbiome-based interventions for stroke.

## Methods

### Study selection & inclusion criteria

An initial search was conducted using PubMed via the R package pubmedR^61^ to identify relevant studies. The following query (conducted 30/09/2025) was used to identify stroke microbiota studies: "((microbiota[Title] OR microbiome[Title] OR gut microbiota[Title] OR gut microbiome[Title] OR dysbiosis[Title] OR gut[Title] OR bacterial[Title] OR intestinal microbiota[Title] OR intestinal microbiome[Title]) AND (stroke[Title] OR cerebral ischemia[Title] OR brain infarction[Title] OR ischemic stroke[Title] OR ischaemic stroke[Title] OR cerebrovascular accident[Title] OR cerebral infarction[Title] OR brain ischemia[Title] OR poststroke[Title] OR post-stroke[Title])) AND (2010/01/01[Date -Publication] : 2025/09/30[Date -Publication]) AND (english[Language]) NOT review[Publication Type])". This search yielded 343 potential studies for inclusion. Studies were considered for inclusion if they obtained faecal samples (swab or fresh stool) from IS patients, sampled within the acute phase (<1 week after stroke onset). Results were then manually curated to remove non-relevant and animal studies, yielding 66 potential studies for inclusion. Of these, 34 did not have publicly available data and a further 19 were missing the required metadata. Amongst these 13 studies, it was not possible to link raw data to metadata for a single study, yielding a total of 12 for meta-analysis. Data and metadata were obtained via the European Nucleotide Archive (ENA) or by contacting the authors directly. In addition to published studies, we included one dataset comprising unpublished data (HouldenAUnpublished) and also sequenced one additional cohort as part of this study (SorbieAUnpublished).

### Study design and enrolment – SorbieAUnpublished cohort

Patients included in this study were enrolled between June 2024 and November 2024 at the Department of Neurology (Stroke Unit) of the Lausanne University Hospital (CHUV, Lausanne, Switzerland). Inclusion criteria were adult patients (≥ 18 years) diagnosed with acute IS whose clinical data were recorded in the Acute STroke Registry and Analysis of Lausanne (ASTRAL)^62^, and who provided written informed consent (obtained from the patient or a legal representative in cases of incapacity). No additional exclusion criteria were applied. Fresh stool samples were collected from enrolled participants during hospitalisation and stored at −80 °C until DNA extraction.

### Bacterial DNA extraction -SorbieAUnpublished cohort

∼100 mg of fresh stool sample was used to extract and purify microbial genomic DNA using the DNeasy PowerLyzer PowerSoil Kit (QIAGEN) according to manufacturer’s instructions. The concentration of extracted microbial genomic DNA was measured using a NanoDrop ND-1000 Spectrophotometer (Thermo Fisher).

### Shotgun Metagenomic sequencing

Sequencing was performed by Novogene (Martinsried, Germany), according to standard procedures. Samples were sequenced on an Illumina NovaSeq X plus series machine using 2x150bp paired-end reads, yielding an average depth of 5Gbp per sample.

### Processing of 16S rRNA and Shotgun Metagenomic data

Sequencing data were retrieved from either the ENA (see Table X for accessions) or in the case of HaakB2020^6^, HouldenAUnpublished, HammondT2022^63^ and LledósM2023/2025^8,9^ directly from authors. The remaining dataset, SorbieAUnpublished, was sequenced as part of this study. Included 16S studies spanned two overlapping hypervariable regions, V3-V4 and V4. A full list of the 13 datasets analysed in this study, can be found in Table 1. All raw 16S and MGX data were re-processed using standardised pipelines^26,64^. 16S data were analysed using a modified version of our in-house processing pipeline, based on DADA2, to generate amplicon sequence variants (ASVs)^26,64^. Briefly, primers, if present, were removed using cutadapt^65^. Only forward reads were used to enable consistency in trimming parameters, with all studies trimmed to 151bp, except for YinJ2015, where read length after primer removal was <150bp; thus, in this case reads were trimmed to 101bp. After removal of chimeric sequences, taxonomy was assigned within DADA2 using the GTDB_bac120_arc53_ssu_r207 database. To reduce noise, only ASV sequences with >0.25% relative abundance in at least one sample were retained for analysis^66^. Quality control of MGX data was performed as previously described^24^. Taxonomic profiling of MGX data was performed using MetaPhlAn version “3.0.2”, with the database version: “mpa_v30_CHOCOPhlAn_201901”^27^. Functional profiling of MGX data was performed with HUMAnN version “3.0.0.alpha.3”, in UniRef90 search mode^27^. Resulting profiles were normalised to relative abundance and regrouped into Level-4 enzyme commission (EC) categories and KEGG orthologs, before being split into stratified and unstratified files with the humann_split_stratified_table.py script.

### Metadata harmonisation

Information denoting sampling and DNA extraction method, sequencer and hypervariable region and primers used in the case of 16S data as well as study location, centre in case of multi-site recruitment and latitude and longitude, was collected and added to existing metadata. Column names of covariates were modified to a consistent format manually, before standardisation of variable encoding in R. Several studies analysed in the meta-analysis included samples outside of our inclusion criteria and were thus excluded, details of which are described in brief below.

### Cohort description

#### HaakB2020

Patients with haemorrhagic stroke or transient ischaemic attack (TIA), in addition to IS and controls, were included in this dataset, which were removed and excluded from analysis. Complete information on patient groups is detailed in the original publication^6^.

#### HammondT2022

Patient samples were obtained at multiple timepoints; thus data were filtered to include only controls and IS patients at admission. Complete information on patient groups is detailed in the original publication^63^.

#### HeQ2024

This study sequenced oral and faecal microbiota from IS patients. Oral and faecal raw data were deposited separately, thus only stool data (PRJNA1112525) was downloaded and used for analysis.

#### HouldenAUnpublished

This study included 5 traumatic brain injury (TBI) patients in addition to 10 IS and 6 controls. Samples from patients with TBI were excluded from analysis.

#### HuangQ2024

Patients with haemorrhagic stroke, in addition to IS and controls, were included in this dataset and were removed and excluded from analysis. Complete information on patient groups is detailed in the original publication^67^.

#### LiaoY2022

This study obtained both oral samples and faecal swabs. As these were not separated at the raw data level, all data from this study was processed together, before excluding oral samples based on the metadata.

#### LledósM2023/2025

Patients with haemorrhagic stroke and TIA were also included as part of this study and excluded from analysis. Complete information on patient groups is detailed in the original publications^8,9^.

#### LingY2020

No data were excluded from this cohort.

#### SorbieAUnpublished

No data were excluded from this cohort.

#### XiaGH2019

Xia et al 2019 included a training (Cohort 1) and validation (Cohort 2) cohort in their study. Cohort 1 was excluded as samples had a read length <100, which was incompatible with our data analysis pipeline. Complete information regarding the methods and patient groups can be found in the original publication^33^.

#### XiaGH2021

No data were excluded from this cohort.

#### XuK2021

Xu et al 2021 also included a training (Cohort 1) and validation (Cohort 2) cohort, however samples in Cohort 2 were excluded for the same reason as Cohort 1, described under *XiaGH2019* above.

#### YinJ2015

No data were excluded from this cohort.

### Dataset processing

Post-metadata harmonisation, microbiome profiles, as well as standardised metadata were loaded into R with phyloseq^26,68^. For 16S data, samples with <5000 reads were removed which resulted in a total of 8 samples (all from HaakB2020) being excluded from further analysis. To generate combined datasets, per-study phyloseq objects were summed to genus level, using the microbiome R package and normalised to relative abundance^69^. Normalised counts were then combined, keeping genera present in at least 30% of studies. NA values, denoting taxa not detected in a given study, were replaced with zeroes. For MGX data, MetaPhlAn profiles were loaded into R with phyloseq, filtered to species level and then normalised to relative abundance. Functional profiles, including level-4 EC, KEGG ortholog and pathway data, were loaded into R using custom scripts. Combined MGX datasets were generated as described for 16S data. Finally, for all data types, separate phyloseq objects were generated according to analysis-type, generating per-study and combined objects for case-control, severity and outcome analyses, keeping samples where the respective metadata was recorded.

### Analysis of curatedMetagenomicData datasets

Publicly available MGX data were obtained via the curatedMetagenomicData (cMD) R package (version 3.13.0). Metadata was initially filtered to include studies with the country of origin matching that of MGX studies included in this manuscript (USA, Spain, and Switzerland), however due to limited representation of datasets from these countries in cMD, we expanded the filtering parameters to include neighbouring countries (Canada, Germany, Austria, France and Italy). Metadata was further filtered for stool samples, from adults (≥18 years old) or seniors (≥65 years old). Samples from patients treated with antibiotics were also excluded from downstream analysis.

### Alpha-diversity analyses

Per-study analyses of alpha-diversity (Richness, Shannon-effective and Inverse Simpson) were calculated on minimum-sum normalised ASV or relative abundance normalised species-level matrices as described previously^26,64^. Meta-analysis of alpha-diversity metrics was performed by taking the ASV or species-level estimates for each metric, for 16S and MGX data respectively, and calculating Hedges’ g in each study, via the escalc function of the metafor R package. These estimates were then pooled and analysed with metafor’s rma function, using default parameters^70^. Resulting p-values were adjusted for multiple comparisons, using the Benjamini-Hochberg procedure, with a q-value <0.05 considered significant.

### Beta-diversity analyses

To measure the impact of stroke on microbiome composition, compositional (Aitchison) and non-compositional (Bray-Curtis, UniFrac, Weighted UniFrac and Generalized UniFrac) metrics were calculated for each dataset, on per-study ASV or species-level matrices normalised as described above^71,72^. Combined analysis of beta-diversity was performed on genus and species-level matrices for 16S and MGX data respectively, using Bray-Curtis distance. In both cases, differences between stroke and control or severity levels, were detected with permutational multivariate analysis of variance (PERMANOVA), using the adonis2 function of the vegan R package^73,74^. To visualise fine-grained differences between groups, boxplots of coordinates on the first principal coordinate were added with the ggside R package^75^.

To test the contribution of stroke and other recorded host variables to microbiome composition, we employed two approaches. Firstly, demographic, technical and other variables pertinent to stroke or stroke risk factors were selected. PERMANOVA was subsequently conducted per variable, across each study (16S: ASVs; MGX: species) and in the combined dataset (16S: genus; MGX: species), blocking for study where appropriate. Analyses were restricted to samples where the variable in question was non-missing, using the “na.omit” argument of adonis2. Finally, to test the unique contribution of stroke after accounting for other known sources of variation, we again used adonis2, employing a multivariable model to test terms sequentially (*Bray-Curtis distance ∼ study + sex + age + class*). Additional models testing variables not available across all samples were also ran to address the impact of other potentially important covariates (16S: *Bray-Curtis distance ∼ study + sex + diabetes + hypertension + age + class*, MGX: *Bray-Curtis distance ∼ study + sex + diabetes + hypertension + smoker + cardiovascular disease + age + class*). Where necessary, p-values were adjusted for multiple comparisons, using the Benjamini-Hochberg procedure, with a q-value <0.05 considered significant.

### Differential abundance and random-effects meta-analysis

Per-study differential abundance on genus-level 16S data and species-level MGX data was carried out using MaAsLin2 (version 1.26.0) on CLR-transformed matrices^40^. Low-abundant features (16S: ≥10 reads in 5% of samples, MGX: ≥1x10^-6^ relative abundance in 5% samples) were filtered prior to analysis. To enable comparable effect sizes between 16S and MGX datasets, a small pseudocount (1x10^-6^) was added to each matrix before relative abundance and subsequent CLR-transformation. In cases where meta-analysis was possible, study-level estimates were pooled using random-effects meta-analysis, employing REML estimation of between-study variance, as implemented in the rma function from the metafor R package^70^. A given taxon was considered for meta-analysis if present in at least 60% of studies. In cases where meta-analysis was not possible, i.e. where there was a substantial imbalance in sample size between studies or where only one level of the variable being considered for analysis was present, analyses were conducted on the combined dataset, using MaAsLin2, as described above, except with stricter filtering of low abundant features (MGX: ≥1x10^-6^ relative abundance in 30% samples), to approximate the two-step filtering used in the meta-analytic approach. All p-values were adjusted for multiple comparisons, using the Benjamini-Hochberg procedure, with a q-value <0.25 considered significant.

### Machine-learning approaches

Machine-learning analyses were conducted using the SIAMCAT R package (version 2.16.0)^38^. Model selection and dataset filtering were carried out for stroke and 90-day outcome prediction tasks separately. Datasets were normalised in the same manner as used for differential abundance analysis. Prior to model training, a range of prevalence thresholds (0.05, 0.1, 0.2, 0.3) and models -Elastic net regression, random forest, both implementations of lasso regression and ridge regression -were tested. The model and prevalence threshold were selected on a per task basis, based on the combination achieving the highest AUC across both 16S and MGX data. Random forest models were used to predict stroke, while ridge regression models were used to predict outcome. All models were trained using 5-fold cross-validation, with 5 rounds of resampling, or in the case of studies with a small sample size (n <50), leave-one-out cross-validation (LOOCV).

To assess the ability of models to predict stroke risk factors, variables were first dichotomised and Random forest models trained to discriminate between samples with and without the respective risk factor. Ageing was defined as patients ≥65 years old at the time of sampling and obesity was defined as those with a BMI ≥30. All models were trained as described above.

### False-positive rate analysis

To assess whether controls with stroke-risk factors were more likely to be incorrectly classified, we extracted the prediction matrix from models trained on the combined datasets (16S & MGX) to predict stroke and calculated the mean prediction probability across folds. We then generated a contingency table of true negatives (TN) and false positives (FP), operationally defining FP as samples labelled as control, but with a predicted probability above 0.5. Fisher’s exact test was then used to assess whether there was a significant difference in proportions in the number of TN and FP, between controls with and without each respective risk factor. A range of thresholds (0.5-0.8) was tested as a sensitivity analysis, to ensure any differences between groups were not an artifact of threshold selection.

## Data availability

All datasets used in this study are publicly available or were obtained from authors directly (Table 1). 16S rRNA sequencing datasets publicly available prior to publication are available in the European Nucleotide Archive (ENA) and can be obtained via the following accessions: HeQ2024: PRJNA1112525, HuangQ2024: PRJNA783129, LiaoY2022: PRJNA764274, LingY2020: PRJNA588869, XiaGH2019: PRJNA734855, XiaGH2021: PRJNA746092, XuK2021: PRJEB38504, YinJ2015: PRJEB9365. Raw data from HaakB2020, HouldenAUnpublished, HammondT2022 and SorbieAUnpublished are available upon request. MGX datasets available prior to publication of this manuscript are available under the following accessions: LledósM2023/2025: PRJEB112493. Where ethical approvals permit, DADA2 ASV tables, MetaPhlAn3 and HUMAnN3 profiles and metadata for the cohorts included in this study are available via Zenodo at (https://zenodo.org/records/25614663).

## Code availability

No original software was developed for this manuscript. All code used for the analysis is available at: https://github.com/adamsorbie/Sorbie_et_al_2026-Stroke-Microbiota

---

**Supplementary Fig. 1.**
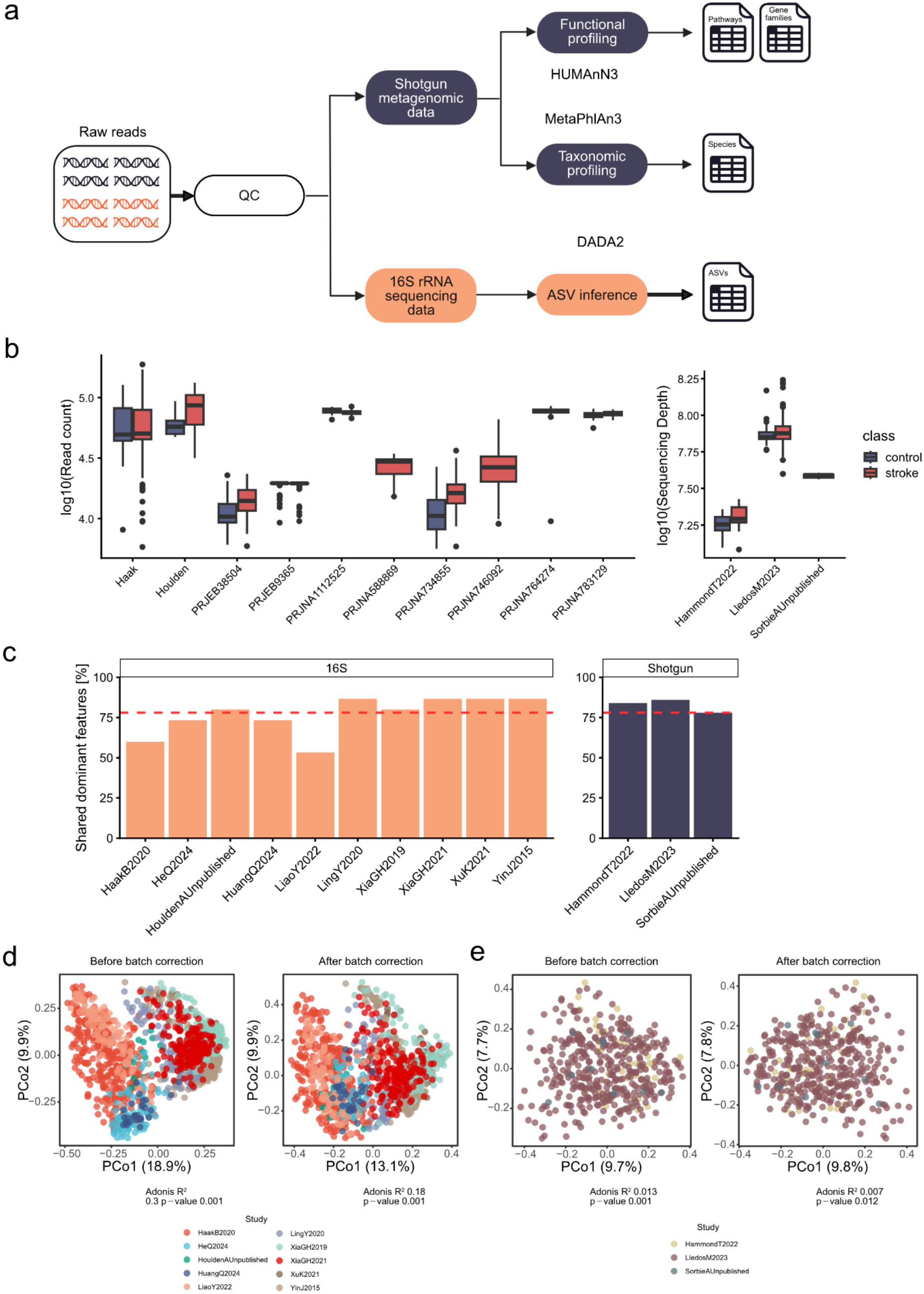
**a,** Schematic depicting the bioinformatic workflow used in our study. Obtained 16S and MGX datasets were processed using standardised pipelines with the same parameters where possible, to minimise technical variability (Created in BioRender: https://BioRender.com/u03s8ho). **b,** Boxplots depicting the total number of reads per sample across 16S datasets, between conditions. Boxes depict the interquartile range (IQR), whiskers extend to furthest non-outlier values (<1.5 times the IQR), with horizontal lines indicating median. **c,** Percentage of shared dominant genera (left) and species (right). **d,** Principal coordinate analysis on Bray-Curtis dissimilarities pre and post-batch correction in 16S and **e,** MGX datasets. Colour indicates study. Significant differences between groups were detected using PERMANOVA.

**Supplementary Fig. 2.**
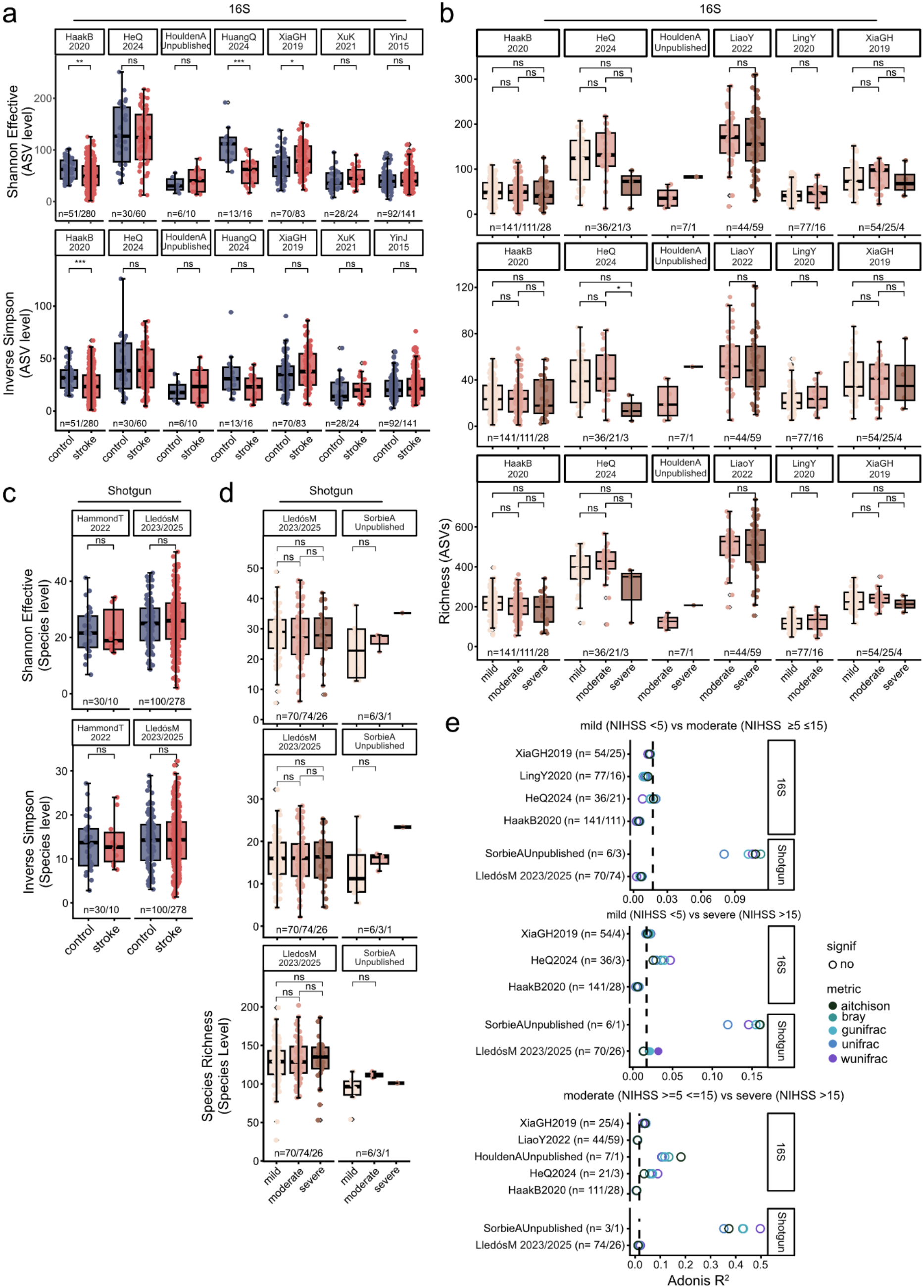
**a,** Boxplots of Shannon effective and Inverse Simpson diversity (ASV level) across case-control stroke microbiota studies. **b,** Boxplots of Shannon effective, Inverse Simpson diversity and Richness (ASV level) comparing severity levels (mild = NIHSS <5, moderate = NIHSS ≥5 ≤15, severe = NIHSS >15) across 16S studies. **c,** Boxplots of Shannon effective and Inverse Simpson diversity (species level) across case-control stroke microbiota studies (MGX). **d,** Boxplots of Shannon effective, Inverse Simpson diversity and Richness (species level) comparing severity levels (mild = NIHSS <5, moderate = NIHSS ≥5≤15, severe = NIHSS >15) across MGX studies. **e,** PERMANOVA test and Adonis R^2^ (explained variance) of various beta-diversity metrics across each study. Points are filled when adjusted p-value <0.05. Significant differences between groups were determined using unpaired Wilcoxon tests (p-value: * = p < 0.05, ** = p < 0.01, *** = p < 0.001).

**Supplementary Fig. 3.**
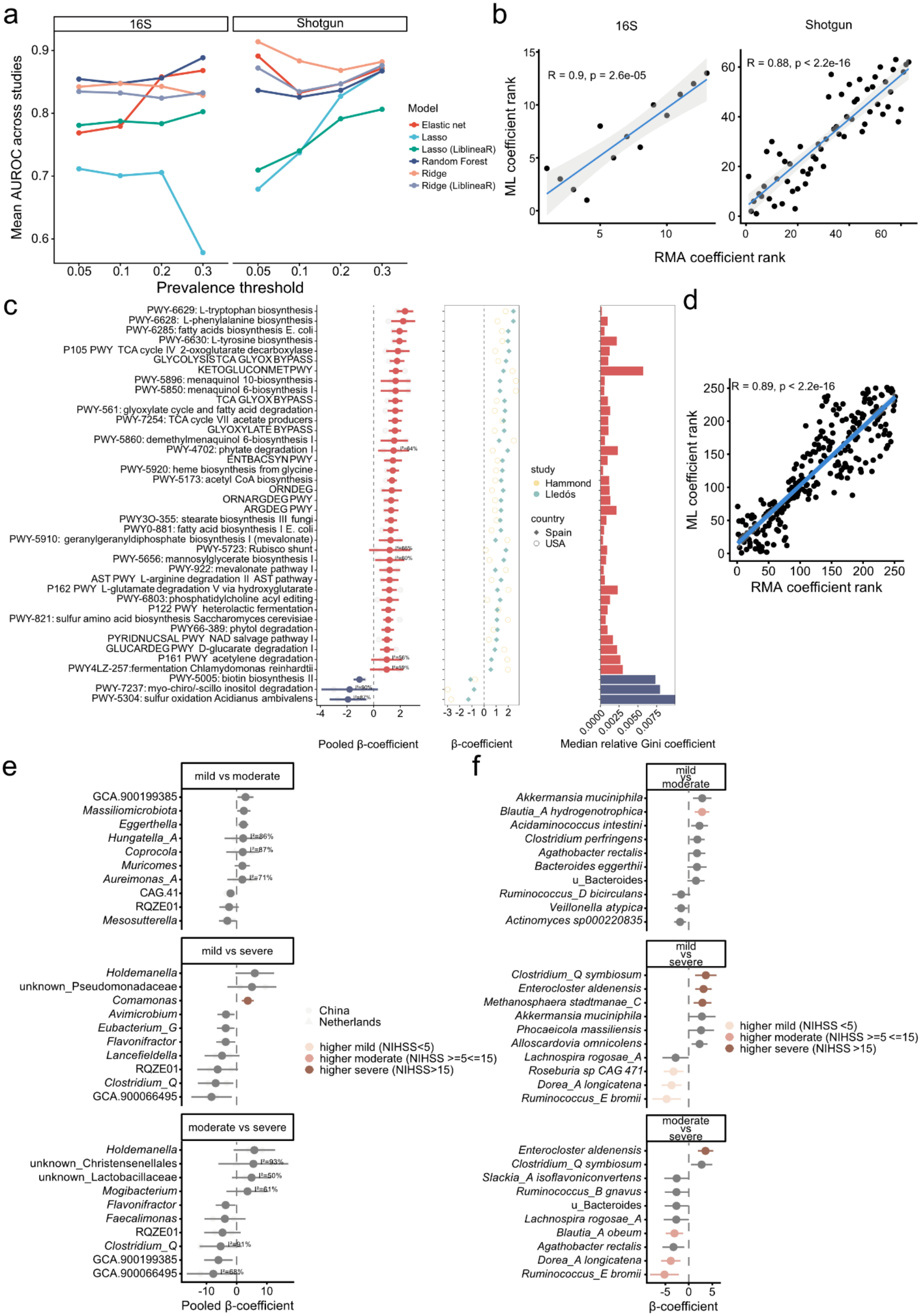
**a**, Mean area-under the receiver operating characteristic curve (AUCROC) of elastic net, lasso, random forest, and ridge models trained to discriminate stroke from control based on microbiota profiles per study. Models were tested across various feature prevalence thresholds ranging from 5 to 30% in both 16S and MGX datasets. **b,** Correlation between meta-analysis coefficients and machine-learning model feature Gini coefficients in 16S (left) and MGX (right) data. **c,** MetaCyc pathways significantly (q <0.25) associated with stroke across MGX studies. Left panels depict forest plots of pooled estimates for control-enriched pathways (blue) and stroke-enriched (pink). Bars indicate 95% confidence intervals. I^2^ values measuring heterogeneity are shown if ≥ 50%. Middle panel depicts per-study coefficients calculated using MaAsLin2, with colour representing study, and shape study country. Right panel depicts median relative Gini coefficients for each taxon derived from combined Random Forest models. **d,** Correlation between meta-analysis coefficients and machine-learning model feature Gini coefficients in functional pathway data. Taxa significantly (q <0.25) associated with stroke severity, across 16S **e,** and **f,** MGX studies. Forest plots depict pooled estimates, stratified by comparison. Mild stroke (NIHSS <5) enriched taxa are shown in light pink, moderate (NIHSS ≥5 ≤15) in dark pink and severe (NIHSS >15) enriched in brown. Grey coloured points indicate taxon not significant (q > 0.25) in this comparison.

**Supplementary Fig. 4.**
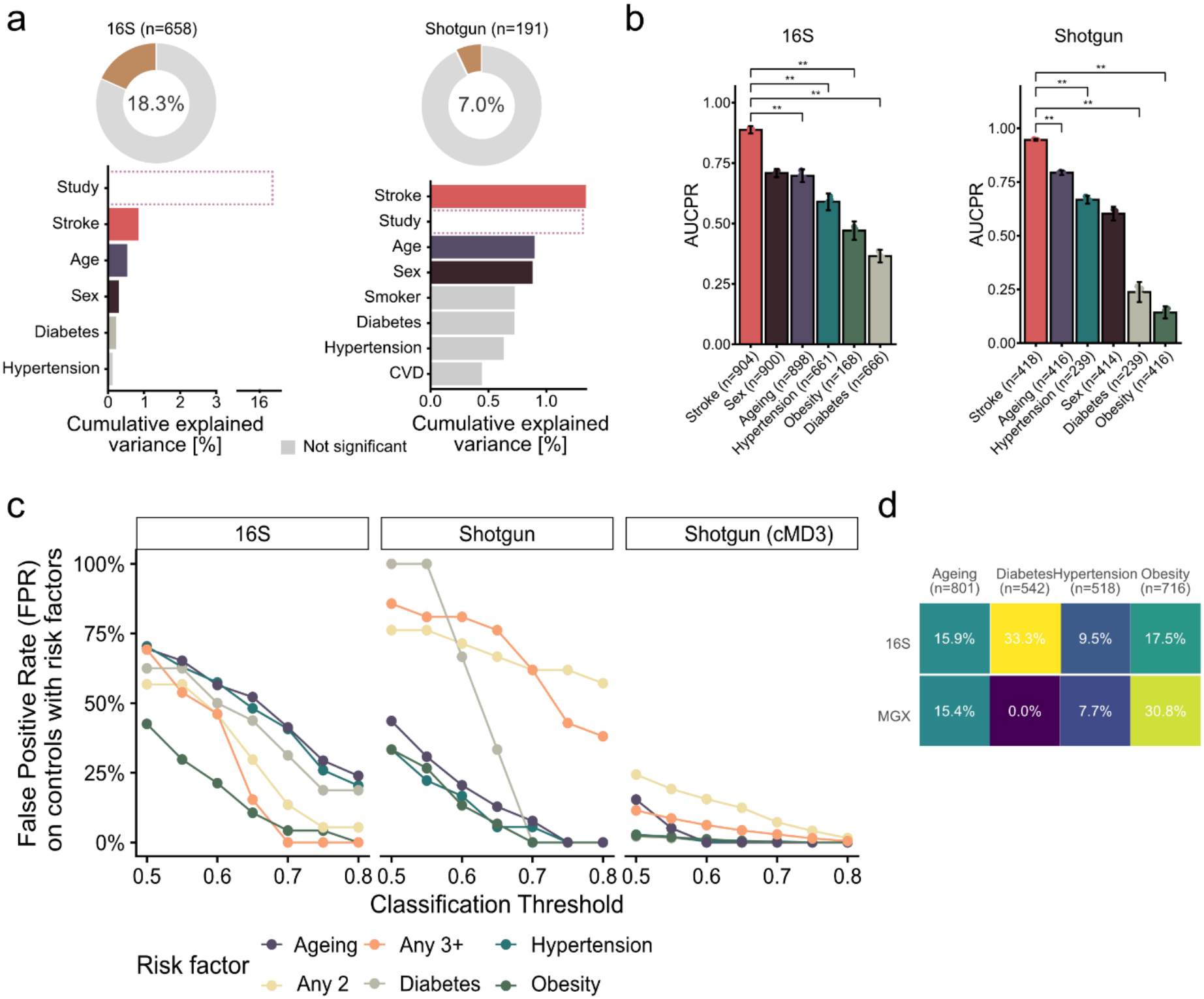
**a,** Donut charts indicating percentage of variance explained by the indicated variables. Barplots underneath depict cumulative adonis R^2^ values for 16S and MGX data. Multivariable models were specified as follows for 16S: *Bray-Curtis distance ∼ study + sex + diabetes + hypertension + age + class* and for MGX: *Bray-Curtis distance ∼ study + sex + diabetes + hypertension + smoker + cardiovascular disease + age + class*. **b,** Barplots depicting Area under the precision-recall curve (AUCPR), of models trained to discriminate between stroke and controls compared to those trained to discriminate patients with and without various stroke risk factors (ageing, diabetes, hypertension, sex) in 16S (left) and (right) MGX data. Statistical significance was determined using unpaired Wilcoxon testing, with stroke as the reference. **c,** False positive rate (FPR) amongst controls with risk factors across classifier decision thresholds (predicted probability, 0.5-0.8). FPR is stratified according to individual or a combination of risk factors. **d,** Heatmap depicting overlap for species-level stroke signatures and species associated with stroke risk factors in samples from curatedMetagenomicData3 data.

**Supplementary Fig. 5.**
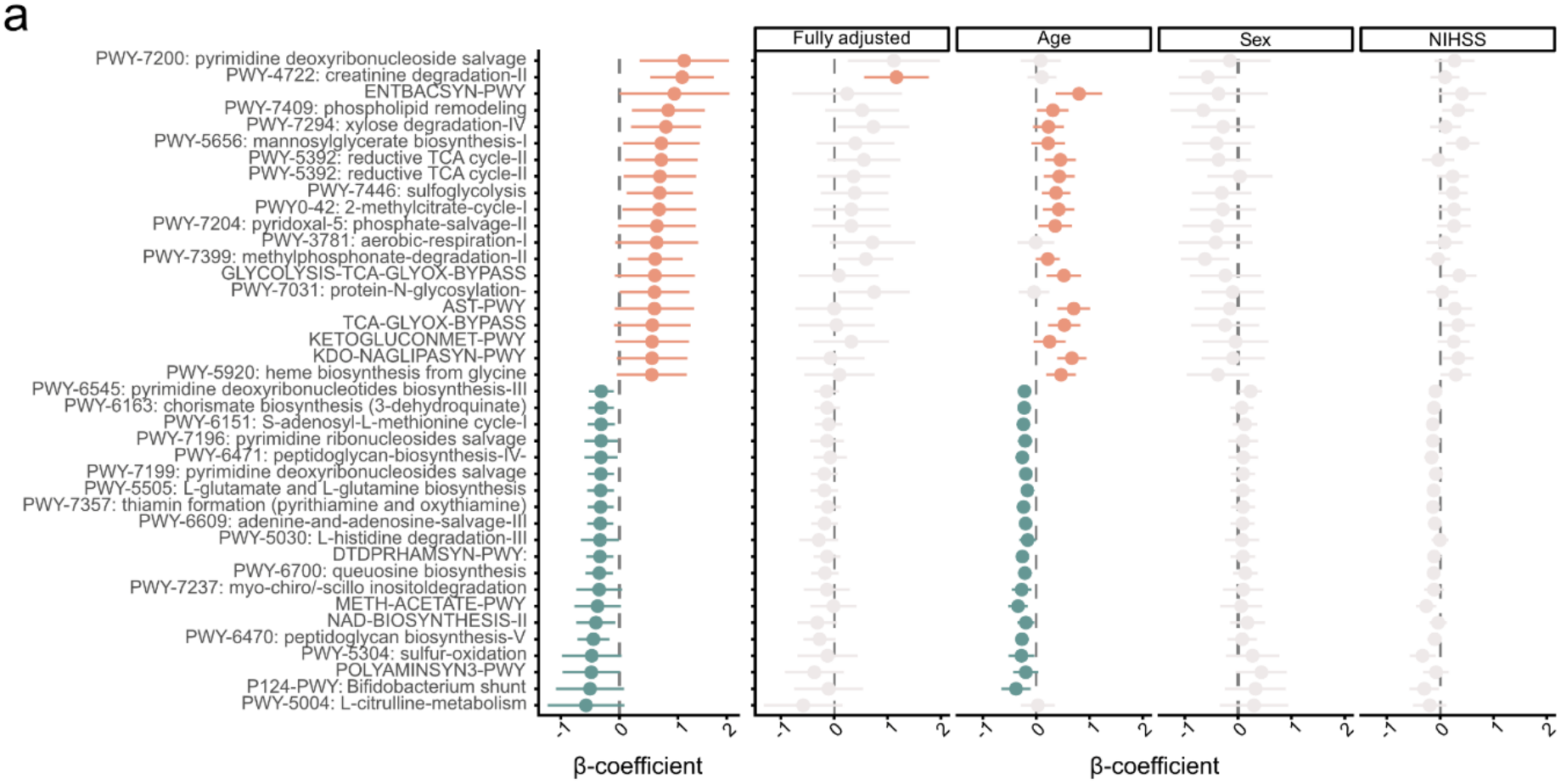
**a,** MetaCyc pathways significantly (q <0.25) associated with stroke outcome (90-day mRS) across MGX studies. Left panels depict unadjusted models, right depict fully adjusted and per-covariate coefficients.

