## Supplementary Tables 1-4 for "Multi-cohort analysis of gut microbiota in patients with ischaemic stroke reveals independent associations with outcome"

**Supplementary table 1 Patient Characteristics by study**

| **Group** | **Characteristic** | **N** | **control**^1^ | **stroke**^1^ | **p-value**^2^ |
| --- | --- | --- | --- | --- | --- |
| HaakB2020 (control n=51, stroke n=280) | **Sex** | 331 |  |  | >0.9 |
|  | F |  | 22 (43%) | 121 (43%) |  |
|  | M |  | 29 (57%) | 159 (57%) |  |
|  | **Age** | 331 | 71 (67, 75) | 73 (62, 81) | 0.6 |
|  | **Hypertension** | 331 | 25 (49%) | 165 (59%) | 0.2 |
|  | **Diabetes** | 331 | 7 (14%) | 53 (19%) | 0.4 |
|  | **Dyslipidaemia** | 0 |  |  |  |
|  | **Atrial fibrillation** | 331 | 4 (7.8%) | 50 (18%) | 0.075 |
|  | **NIHSS score admission** | 280 | N/A | 4 (2, 8) |  |
|  | **Obesity (BMI>30)** | 0 |  |  |  |
|  | **mRS 90 day** | 279 | N/A | 2 (1, 3) |  |
| HouldenAUnpublished (control n=6, stroke n=10) | **Sex** | 15 |  |  | 0.6 |
|  | F |  | 5 (83%) | 6 (67%) |  |
|  | M |  | 1 (17%) | 3 (33%) |  |
|  | **Age** | 13 | 50 (47, 57) | 68 (61, 70) | 0.006 |
|  | **Hypertension** | 16 | 0 (0%) | 1 (10%) | >0.9 |
|  | **Diabetes** | 16 | 1 (17%) | 3 (30%) | >0.9 |
|  | **Dyslipidaemia** | 0 |  |  |  |
|  | **Atrial fibrillation** | 0 |  |  |  |
|  | **NIHSS score admission** | 8 | NA (NA, NA) | 8 (7, 11) |  |
|  | **Obesity (BMI>30)** | 0 |  |  |  |
|  | **mRS 90 day** | 0 |  |  |  |
| XuK2021 (control n=28, stroke n=24) | **Sex** | 52 |  |  | 0.5 |
|  | F |  | 6 (21%) | 3 (13%) |  |
|  | M |  | 22 (79%) | 21 (88%) |  |
|  | **Age** | 52 | 56 (54, 57) | 53 (50, 61) | 0.5 |
|  | **Hypertension** | 0 |  |  |  |
|  | **Diabetes** | 0 |  |  |  |
|  | **Dyslipidaemia** | 0 |  |  |  |
|  | **Atrial fibrillation** | 0 |  |  |  |
|  | **NIHSS score admission** | 0 |  |  |  |
|  | **Obesity (BMI>30)** | 0 |  |  |  |
|  | **mRS 90 day** | 0 |  |  |  |
| YinJ2015 (control n=92, stroke n=141) | **Sex** | 230 |  |  | <0.001 |
|  | F |  | 50 (54%) | 34 (25%) |  |
|  | M |  | 42 (46%) | 104 (75%) |  |
|  | **Age** | 230 | 56 (51, 61) | 63 (55, 71) | <0.001 |
|  | **Hypertension** | 224 | 29 (32%) | 101 (76%) | <0.001 |
|  | **Diabetes** | 229 | 8 (8.7%) | 60 (44%) | <0.001 |
|  | **Dyslipidaemia** | 233 | 72 (78%) | 121 (86%) | 0.13 |
|  | **Atrial fibrillation** | 0 |  |  |  |
|  | **NIHSS score admission** | 0 |  |  |  |
|  | **Obesity (BMI>30)** | 168 | 7 (7.7%) | 3 (3.9%) | 0.3 |
|  | **mRS 90 day** | 0 |  |  |  |
| HeQ2024 (control n=30, stroke n=60) | **Sex** | 90 |  |  | 0.5 |
|  | F |  | 9 (30%) | 22 (37%) |  |
|  | M |  | 21 (70%) | 38 (63%) |  |
|  | **Age** | 90 | 59 (52, 67) | 60 (51, 71) | 0.6 |
|  | **Hypertension** | 90 | 0 (0%) | 44 (73%) | <0.001 |
|  | **Diabetes** | 90 | 0 (0%) | 18 (30%) | <0.001 |
|  | **Dyslipidaemia** | 90 | 0 (0%) | 16 (27%) | 0.002 |
|  | **Atrial fibrillation** | 0 |  |  |  |
|  | **NIHSS score admission** | 60 |  | 4 (2, 6) |  |
|  | **Obesity (BMI>30)** | 0 |  |  |  |
|  | **mRS 90 day** | 60 |  | 1 (0, 3) |  |
| LingY2020 (control n=0, stroke n=93) | **Sex** | 93 |  |  |  |
|  | F |  |  | 31 (33%) |  |
|  | M |  |  | 62 (67%) |  |
|  | **Age** | 93 |  | 70 (63, 79) |  |
|  | **Hypertension** | 93 |  | 67 (72%) |  |
|  | **Diabetes** | 93 |  | 26 (28%) |  |
|  | **Dyslipidaemia** | 92 |  | 44 (48%) |  |
|  | **Atrial fibrillation** | 93 |  | 12 (13%) |  |
|  | **NIHSS score admission** | 93 |  | 1 (1, 3) |  |
|  | **Obesity (BMI>30)** | 93 | 0 (0%) | 6 (6.5%) |  |
|  | **mRS 90 day** | 0 |  |  |  |
| XiaGH2019 (control n=70, stroke n=83) | **Sex** | 153 |  |  | <0.001 |
|  | F |  | 43 (61%) | 20 (24%) |  |
|  | M |  | 27 (39%) | 63 (76%) |  |
|  | **Age** | 153 | 62 (57, 69) | 54 (48, 63) | <0.001 |
|  | **Hypertension** | 0 |  |  |  |
|  | **Diabetes** | 0 |  |  |  |
|  | **Dyslipidaemia** | 0 |  |  |  |
|  | **Atrial fibrillation** | 0 |  |  |  |
|  | **NIHSS score admission** | 83 |  | 3 (2, 6) |  |
|  | **Obesity (BMI>30)** | 0 |  |  |  |
|  | **mRS 90 day** | 0 |  |  |  |
| XiaGH2021 (control n=0, stroke n=188) | **Sex** | 188 |  |  |  |
|  | F |  |  | 63 (34%) |  |
|  | M |  |  | 125 (66%) |  |
|  | **Age** | 188 |  | 59 (50, 68) |  |
|  | **Hypertension** | 0 |  |  |  |
|  | **Diabetes** | 0 |  |  |  |
|  | **Dyslipidaemia** | 0 |  |  |  |
|  | **Atrial fibrillation** | 0 |  |  |  |
|  | **NIHSS score admission** | 0 |  |  |  |
|  | **Obesity (BMI>30)** | 0 |  |  |  |
|  | **mRS 90 day** | 0 |  |  |  |
| LiaoY2022 (control n=0, stroke n=103) | **Sex** | 103 |  |  |  |
|  | F |  |  | 43 (42%) |  |
|  | M |  |  | 60 (58%) |  |
|  | **Age** | 103 |  | 65 (58, 74) |  |
|  | **Hypertension** | 103 |  | 70 (68%) |  |
|  | **Diabetes** | 103 |  | 35 (34%) |  |
|  | **Dyslipidaemia** | 0 |  |  |  |
|  | **Atrial fibrillation** | 103 |  | 38 (37%) |  |
|  | **NIHSS score admission** | 103 |  | 17 (13, 20) |  |
|  | **Obesity (BMI>30)** | 0 |  |  |  |
|  | **mRS 90 day** | 103 |  | 3 (1, 4) |  |
| HuangQ2024 (control n=13, stroke n=16) | **Sex** | 29 |  |  | 0.2 |
|  | F |  | 7 (54%) | 5 (31%) |  |
|  | M |  | 6 (46%) | 11 (69%) |  |
|  | **Age** | 29 | 59 (57, 64) | 64 (54, 72) | 0.5 |
|  | **Hypertension** | 0 |  |  |  |
|  | **Diabetes** | 0 |  |  |  |
|  | **Dyslipidaemia** | 0 |  |  |  |
|  | **Atrial fibrillation** | 0 |  |  |  |
|  | **NIHSS score admission** | 0 |  |  |  |
|  | **Obesity (BMI>30)** | 0 |  |  |  |
|  | **mRS 90 day** | 0 |  |  |  |
| HammondT2022 (control n=30, stroke n=10) | **Sex** | 39 |  |  | >0.9 |
|  | F |  | 24 (83%) | 8 (80%) |  |
|  | M |  | 5 (17%) | 2 (20%) |  |
|  | **Age** | 39 | 65 (62, 69) | 67 (54, 74) | 0.8 |
|  | **Hypertension** | 39 | 13 (45%) | 7 (70%) | 0.3 |
|  | **Diabetes** | 39 | 3 (10%) | 3 (30%) | 0.2 |
|  | **Dyslipidaemia** | 38 | 9 (31%) | 7 (78%) | 0.021 |
|  | **Atrial fibrillation** | 38 | 1 (3.4%) | 4 (44%) | 0.008 |
|  | **NIHSS score admission** | 0 |  |  |  |
|  | **Obesity (BMI>30)** | 38 | 8 (28%) | 5 (56%) | 0.2 |
|  | **mRS 90 day** | 0 |  |  |  |
| LledósM2023/2025 (control n=100, stroke n=278) | **Sex** | 375 |  |  | 0.042 |
|  | F |  | 57 (59%) | 130 (47%) |  |
|  | M |  | 40 (41%) | 148 (53%) |  |
|  | **Age** | 377 | 58 (55, 63) | 78 (66, 84) | <0.001 |
|  | **Hypertension** | 200 | 5 (21%) | 127 (72%) | <0.001 |
|  | **Diabetes** | 200 | 0 (0%) | 45 (26%) | 0.005 |
|  | **Dyslipidaemia** | 200 | 8 (33%) | 103 (59%) | 0.020 |
|  | **Atrial fibrillation** | 190 | 0 (0%) | 43 (25%) | 0.015 |
|  | **NIHSS score admission** | 170 | N/A | 6 (3, 12) |  |
|  | **Obesity (BMI>30)** | 378 | 0 (0%) | 9 (3.2%) | 0.12 |
|  | **mRS 90 day** | 109 | N/A | 2 (1, 4) |  |
| SorbieAUnpublished (control n=0, stroke n=10) | **Sex** | 10 |  |  |  |
|  | F |  |  | 1 (10%) |  |
|  | M |  |  | 9 (90%) |  |
|  | **Age** | 10 |  | 60 (44, 70) |  |
|  | **Hypertension** | 10 |  | 6 (60%) |  |
|  | **Diabetes** | 10 |  | 3 (30%) |  |
|  | **Dyslipidaemia** | 10 |  | 7 (70%) |  |
|  | **Atrial fibrillation** | 10 |  | 1 (10%) |  |
|  | **NIHSS score admission** | 10 |  | 3 (1, 5) |  |
|  | **Obesity (BMI>30)** | 0 |  |  |  |
|  | **mRS 90 day** | 10 |  | 2 (1, 2) |  |
| ^1^n (%); Median (Q1, Q3) | | | | | |
| ^2^Pearson's Chi-squared test; Wilcoxon rank sum test | | | | | |

Supplementary table 2 MetaCy pathway associations - stroke vs control

| **MetaCyc ID** | **Pathway** | **Coef.** | **95% CI** | **I² (%)** | **p** | **q** |
| --- | --- | --- | --- | --- | --- | --- |
| PWY-6168 | flavin biosynthesis III fungi | -0.73 | -0.89 to -0.57 | 0.0 | <0.001 | **<0.001** |
| PWY0-1586 | peptidoglycan maturation meso diaminopimelate containing | -0.56 | -0.68 to -0.43 | 0.0 | <0.001 | **<0.001** |
| COBALSYN-PWY | adenosylcobalamin salvage from cobinamide I | -0.65 | -0.79 to -0.50 | 0.0 | <0.001 | **<0.001** |
| PWY-5505 | L-glutamate and L-glutamine biosynthesis | -0.82 | -1.00 to -0.64 | 0.0 | <0.001 | **<0.001** |
| THISYN-PWY | superpathway of thiamin diphosphate biosynthesis I | -0.67 | -0.83 to -0.52 | 0.0 | <0.001 | **<0.001** |
| COLANSYN-PWY | colanic acid building blocks biosynthesis | -0.53 | -0.65 to -0.41 | 0.0 | <0.001 | **<0.001** |
| PWY0-1261 | anhydromuropeptides recycling | -0.64 | -0.78 to -0.49 | 0.0 | <0.001 | **<0.001** |
| RIBOSYN2-PWY | flavin biosynthesis I bacteria and plants | -0.74 | -0.91 to -0.57 | 0.0 | <0.001 | **<0.001** |
| PWY-6897 | thiamin salvage II | -0.65 | -0.80 to -0.50 | 0.0 | <0.001 | **<0.001** |
| PWY-5667 | CDP diacylglycerol biosynthesis I | -0.65 | -0.81 to -0.50 | 0.0 | <0.001 | **<0.001** |
| PWY0-1319 | CDP diacylglycerol biosynthesis II | -0.65 | -0.81 to -0.50 | 0.0 | <0.001 | **<0.001** |
| PWY-6892 | thiazole biosynthesis I E coli | -0.63 | -0.77 to -0.48 | 0.0 | <0.001 | **<0.001** |
| PWY-5695 | urate biosynthesis inosine 5 phosphate degradation | -0.62 | -0.77 to -0.47 | 0.0 | <0.001 | **<0.001** |
| PWY-621 | sucrose degradation III sucrose invertase | -0.62 | -0.77 to -0.47 | 0.0 | <0.001 | **<0.001** |
| PWY-1042 | glycolysis IV plant cytosol | -0.63 | -0.79 to -0.48 | 0.0 | <0.001 | **<0.001** |
| PANTO-PWY | phosphopantothenate biosynthesis I | -0.66 | -0.83 to -0.50 | 0.0 | <0.001 | **<0.001** |
| PWY-7357 | thiamin formation from pyrithiamine and oxythiamine yeast | -0.66 | -0.82 to -0.50 | 0.0 | <0.001 | **<0.001** |
| PWY-7323 | superpathway of GDP mannose derived O antigen building blocks biosynthesis | -0.59 | -0.74 to -0.45 | 0.0 | <0.001 | **<0.001** |
| PWY-6703 | preQ0 biosynthesis | -0.70 | -0.87 to -0.53 | 0.0 | <0.001 | **<0.001** |
| CALVIN-PWY | Calvin Benson Bassham cycle | -0.56 | -0.69 to -0.42 | 0.0 | <0.001 | **<0.001** |
| THISYNARA-PWY | superpathway of thiamin diphosphate biosynthesis III eukaryotes | -0.65 | -0.81 to -0.49 | 0.0 | <0.001 | **<0.001** |
| TRPSYN-PWY | L-tryptophan biosynthesis | -0.63 | -0.79 to -0.47 | 0.0 | <0.001 | **<0.001** |
| PWY-6700 | queuosine biosynthesis | -0.72 | -0.90 to -0.54 | 0.0 | <0.001 | **<0.001** |
| PWY-6527 | stachyose degradation | -0.64 | -0.80 to -0.48 | 0.0 | <0.001 | **<0.001** |
| PWY-5154 | L-arginine biosynthesis III via N acetyl L-citrulline | -0.64 | -0.81 to -0.48 | 0.0 | <0.001 | **<0.001** |
| PWY-7456 | mannan degradation | -0.80 | -1.00 to -0.60 | 0.0 | <0.001 | **<0.001** |
| PWY0-1296 | purine ribonucleosides degradation | -0.64 | -0.80 to -0.48 | 0.0 | <0.001 | **<0.001** |
| PWY-6151 | S adenosyl L-methionine cycle I | -0.67 | -0.84 to -0.50 | 0.0 | <0.001 | **<0.001** |
| COMPLETE-ARO-PWY | superpathway of aromatic amino acid biosynthesis | -0.62 | -0.78 to -0.47 | 0.0 | <0.001 | **<0.001** |
| GLUTORN-PWY | L-ornithine biosynthesis | -0.61 | -0.76 to -0.45 | 0.0 | <0.001 | **<0.001** |
| PWY-6163 | chorismate biosynthesis from 3 dehydroquinate | -0.64 | -0.80 to -0.48 | 0.0 | <0.001 | **<0.001** |
| PWY-6737 | starch degradation V | -0.66 | -0.82 to -0.49 | 0.0 | <0.001 | **<0.001** |
| PANTOSYN-PWY | pantothenate and coenzyme A biosynthesis I | -0.65 | -0.81 to -0.48 | 0.0 | <0.001 | **<0.001** |
| PWY-6609 | adenine and adenosine salvage III | -0.66 | -0.83 to -0.49 | 0.0 | <0.001 | **<0.001** |
| ASPASN-PWY | superpathway of L-aspartate and L-asparagine biosynthesis | -0.54 | -0.68 to -0.40 | 0.0 | <0.001 | **<0.001** |
| GALACT-GLUCUROCAT-PWY | superpathway of hexuronide and hexuronate degradation | -0.65 | -0.81 to -0.48 | 0.0 | <0.001 | **<0.001** |
| PWY-7111 | pyruvate fermentation to isobutanol engineered | -0.57 | -0.72 to -0.43 | 0.0 | <0.001 | **<0.001** |
| PWY-6317 | galactose degradation I Leloir pathway | -0.60 | -0.75 to -0.45 | 0.0 | <0.001 | **<0.001** |
| ARO-PWY | chorismate biosynthesis I | -0.61 | -0.77 to -0.45 | 0.0 | <0.001 | **<0.001** |
| PWY66-422 | D galactose degradation V Leloir pathway | -0.58 | -0.73 to -0.43 | 0.0 | <0.001 | **<0.001** |
| ILEUSYN-PWY | L-isoleucine biosynthesis I from threonine | -0.58 | -0.73 to -0.43 | 0.0 | <0.001 | **<0.001** |
| VALSYN-PWY | L-valine biosynthesis | -0.58 | -0.73 to -0.43 | 0.0 | <0.001 | **<0.001** |
| TRNA-CHARGING-PWY | tRNA charging | -0.63 | -0.79 to -0.46 | 0.0 | <0.001 | **<0.001** |
| PHOSLIPSYN-PWY | superpathway of phospholipid biosynthesis I bacteria | -0.54 | -0.69 to -0.40 | 0.0 | <0.001 | **<0.001** |
| PWY-6305 | putrescine biosynthesis IV | -0.56 | -0.71 to -0.41 | 0.0 | <0.001 | **<0.001** |
| PWY-6385 | peptidoglycan biosynthesis III mycobacteria | -0.62 | -0.78 to -0.45 | 0.0 | <0.001 | **<0.001** |
| PWY-7219 | adenosine ribonucleotides de novo biosynthesis | -0.61 | -0.78 to -0.45 | 0.0 | <0.001 | **<0.001** |
| PWY-6629 | superpathway of L-tryptophan biosynthesis | 2.36 | 1.74 to 2.98 | 0.0 | <0.001 | **<0.001** |
| PWY-724 | superpathway of L-lysine L-threonine and L-methionine biosynthesis II | -0.57 | -0.73 to -0.42 | 0.0 | <0.001 | **<0.001** |
| PWY-5173 | superpathway of acetyl-CoA biosynthesis | 1.38 | 1.01 to 1.75 | 0.0 | <0.001 | **<0.001** |
| PWY-4242 | pantothenate and coenzyme A biosynthesis III | -0.62 | -0.78 to -0.45 | 0.0 | <0.001 | **<0.001** |
| GLYCOGENSYNTH-PWY | glycogen biosynthesis I from ADP D Glucose | -0.57 | -0.73 to -0.42 | 0.0 | <0.001 | **<0.001** |
| RHAMCAT-PWY | L-rhamnose degradation I | -0.59 | -0.74 to -0.43 | 0.0 | <0.001 | **<0.001** |
| PWY-6126 | superpathway of adenosine nucleotides de novo biosynthesis II | -0.53 | -0.67 to -0.38 | 0.0 | <0.001 | **<0.001** |
| PWY-7229 | superpathway of adenosine nucleotides de novo biosynthesis I | -0.53 | -0.67 to -0.39 | 0.0 | <0.001 | **<0.001** |
| PWY-6386 | UDP N acetylmuramoyl pentapeptide biosynthesis II lysine containing | -0.61 | -0.77 to -0.45 | 0.0 | <0.001 | **<0.001** |
| X1CMET2-PWY | N10 formyl tetrahydrofolate biosynthesis | -0.61 | -0.77 to -0.44 | 0.0 | <0.001 | **<0.001** |
| ANAGLYCOLYSIS-PWY | glycolysis III from glucose | -0.55 | -0.69 to -0.40 | 0.0 | <0.001 | **<0.001** |
| PWY-5097 | L-lysine biosynthesis VI | -0.59 | -0.75 to -0.43 | 0.0 | <0.001 | **<0.001** |
| PWY-3001 | superpathway of L-isoleucine biosynthesis I | -0.53 | -0.67 to -0.38 | 0.0 | <0.001 | **<0.001** |
| PWY-7400 | L-arginine biosynthesis IV archaebacteria | -0.59 | -0.74 to -0.43 | 0.0 | <0.001 | **<0.001** |
| ARGSYNBSUB-PWY | L-arginine biosynthesis II acetyl cycle | -0.59 | -0.75 to -0.43 | 0.0 | <0.001 | **<0.001** |
| PWY-6387 | UDP N acetylmuramoyl pentapeptide biosynthesis I meso diaminopimelate containing | -0.61 | -0.77 to -0.44 | 0.0 | <0.001 | **<0.001** |
| PWY-6630 | superpathway of L-tyrosine biosynthesis | 1.94 | 1.41 to 2.46 | 0.0 | <0.001 | **<0.001** |
| ARGSYN-PWY | L-arginine biosynthesis I via L-ornithine | -0.58 | -0.74 to -0.42 | 0.0 | <0.001 | **<0.001** |
| PWY-7282 | 4 amino 2 methyl 5 phosphomethylpyrimidine biosynthesis yeast | -0.57 | -0.72 to -0.41 | 0.0 | <0.001 | **<0.001** |
| PWY-6122 | 5 aminoimidazole ribonucleotide biosynthesis II | -0.57 | -0.73 to -0.41 | 0.0 | <0.001 | **<0.001** |
| PWY-6277 | superpathway of 5 aminoimidazole ribonucleotide biosynthesis | -0.57 | -0.73 to -0.41 | 0.0 | <0.001 | **<0.001** |
| THRESYN-PWY | superpathway of L-threonine biosynthesis | -0.53 | -0.67 to -0.38 | 0.0 | <0.001 | **<0.001** |
| PEPTIDOGLYCANSYN-PWY | peptidoglycan biosynthesis I meso diaminopimelate containing | -0.61 | -0.77 to -0.44 | 0.0 | <0.001 | **<0.001** |
| COA-PWY | coenzyme A biosynthesis I | -0.60 | -0.77 to -0.44 | 0.0 | <0.001 | **<0.001** |
| DTDPRHAMSYN-PWY | dTDP L-rhamnose biosynthesis I | -0.64 | -0.82 to -0.47 | 0.0 | <0.001 | **<0.001** |
| PWY-5686 | UMP biosynthesis | -0.61 | -0.78 to -0.44 | 0.0 | <0.001 | **<0.001** |
| PWY-6545 | pyrimidine deoxyribonucleotides de novo biosynthesis III | -0.61 | -0.77 to -0.44 | 0.0 | <0.001 | **<0.001** |
| HISTSYN-PWY | L-histidine biosynthesis | -0.61 | -0.77 to -0.44 | 0.0 | <0.001 | **<0.001** |
| PYRIDNUCSYN-PWY | NAD biosynthesis I from aspartate | -0.57 | -0.72 to -0.41 | 0.0 | <0.001 | **<0.001** |
| PWY-6121 | 5 aminoimidazole ribonucleotide biosynthesis I | -0.56 | -0.72 to -0.41 | 0.0 | <0.001 | **<0.001** |
| PWY-7221 | guanosine ribonucleotides de novo biosynthesis | -0.60 | -0.77 to -0.44 | 0.0 | <0.001 | **<0.001** |
| PWY-7539 | 6 hydroxymethyl dihydropterin diphosphate biosynthesis III Chlamydia | -0.66 | -0.84 to -0.48 | 0.0 | <0.001 | **<0.001** |
| ANAEROFRUCAT-PWY | homolactic fermentation | -0.47 | -0.60 to -0.34 | 0.0 | <0.001 | **<0.001** |
| COA-PWY-1 | coenzyme A biosynthesis II mammalian | -0.61 | -0.78 to -0.44 | 0.0 | <0.001 | **<0.001** |
| DENOVOPURINE2-PWY | superpathway of purine nucleotides de novo biosynthesis II | -0.52 | -0.67 to -0.38 | 0.0 | <0.001 | **<0.001** |
| PWY-6936 | seleno amino acid biosynthesis | -0.49 | -0.63 to -0.36 | 0.0 | <0.001 | **<0.001** |
| PWY-841 | superpathway of purine nucleotides de novo biosynthesis I | -0.53 | -0.68 to -0.38 | 0.0 | <0.001 | **<0.001** |
| PWY-7242 | D fructuronate degradation | -0.67 | -0.86 to -0.48 | 0.0 | <0.001 | **<0.001** |
| PWY-6147 | 6 hydroxymethyl dihydropterin diphosphate biosynthesis I | -0.65 | -0.83 to -0.46 | 0.0 | <0.001 | **<0.001** |
| BRANCHED-CHAIN-AA-SYN-PWY | superpathway of branched amino acid biosynthesis | -0.54 | -0.69 to -0.38 | 0.0 | <0.001 | **<0.001** |
| PWY-2942 | L-lysine biosynthesis III | -0.56 | -0.71 to -0.40 | 0.0 | <0.001 | **<0.001** |
| PWY4FS-8 | phosphatidylglycerol biosynthesis II non plastidic | -0.51 | -0.66 to -0.37 | 0.0 | <0.001 | **<0.001** |
| PWY4FS-7 | phosphatidylglycerol biosynthesis I plastidic | -0.51 | -0.66 to -0.37 | 0.0 | <0.001 | **<0.001** |
| SER-GLYSYN-PWY | superpathway of L-serine and glycine biosynthesis I | -0.51 | -0.65 to -0.36 | 0.0 | <0.001 | **<0.001** |
| NONOXIPENT-PWY | pentose phosphate pathway non oxidative branch | -0.43 | -0.56 to -0.31 | 0.0 | <0.001 | **<0.001** |
| PWY-6125 | superpathway of guanosine nucleotides de novo biosynthesis II | -0.53 | -0.68 to -0.37 | 0.0 | <0.001 | **<0.001** |
| PWY-5103 | L-isoleucine biosynthesis III | -0.52 | -0.68 to -0.37 | 0.0 | <0.001 | **<0.001** |
| PWY-7187 | pyrimidine deoxyribonucleotides de novo biosynthesis II | -0.51 | -0.66 to -0.36 | 0.0 | <0.001 | **<0.001** |
| POLYISOPRENSYN-PWY | polyisoprenoid biosynthesis E coli | -0.54 | -0.70 to -0.38 | 0.0 | <0.001 | **<0.001** |
| PWY-6285 | superpathway of fatty acids biosynthesis E coli | 1.94 | 1.37 to 2.52 | 0.0 | <0.001 | **<0.001** |
| KETOGLUCONMET-PWY | ketogluconate metabolism | 1.66 | 1.17 to 2.16 | 0.0 | <0.001 | **<0.001** |
| GLYOXYLATE-BYPASS | glyoxylate cycle | 1.60 | 1.13 to 2.08 | 0.0 | <0.001 | **<0.001** |
| PWY-7228 | superpathway of guanosine nucleotides de novo biosynthesis I | -0.53 | -0.68 to -0.37 | 0.0 | <0.001 | **<0.001** |
| TEICHOICACID-PWY | teichoic acid poly glycerol biosynthesis | -0.66 | -0.86 to -0.47 | 0.0 | <0.001 | **<0.001** |
| PWY-7208 | superpathway of pyrimidine nucleobases salvage | -0.52 | -0.68 to -0.37 | 0.0 | <0.001 | **<0.001** |
| PWY-6123 | inosine 5 phosphate biosynthesis I | -0.54 | -0.71 to -0.38 | 0.0 | <0.001 | **<0.001** |
| PWY-7220 | adenosine deoxyribonucleotides de novo biosynthesis II | -0.47 | -0.62 to -0.33 | 0.0 | <0.001 | **<0.001** |
| PWY-7222 | guanosine deoxyribonucleotides de novo biosynthesis II | -0.47 | -0.62 to -0.33 | 0.0 | <0.001 | **<0.001** |
| PWY0-166 | superpathway of pyrimidine deoxyribonucleotides de novo biosynthesis E coli | -0.49 | -0.63 to -0.34 | 0.0 | <0.001 | **<0.001** |
| PWY-6124 | inosine 5 phosphate biosynthesis II | -0.54 | -0.71 to -0.38 | 0.0 | <0.001 | **<0.001** |
| PWY-7254 | TCA cycle VII acetate producers | 1.61 | 1.11 to 2.10 | 0.0 | <0.001 | **<0.001** |
| PWY-7184 | pyrimidine deoxyribonucleotides de novo biosynthesis I | -0.48 | -0.64 to -0.33 | 0.0 | <0.001 | **<0.001** |
| OANTIGEN-PWY | O antigen building blocks biosynthesis E coli | -0.50 | -0.66 to -0.35 | 0.0 | <0.001 | **<0.001** |
| GLYCOLYSIS-TCA-GLYOX-BYPASS | superpathway of glycolysis pyruvate dehydrogenase TCA and glyoxylate bypass | 1.76 | 1.20 to 2.32 | 0.0 | <0.001 | **<0.001** |
| PWY-7197 | pyrimidine deoxyribonucleotide phosphorylation | -0.48 | -0.64 to -0.33 | 0.0 | <0.001 | **<0.001** |
| TCA-GLYOX-BYPASS | superpathway of glyoxylate bypass and TCA | 1.63 | 1.11 to 2.16 | 0.0 | <0.001 | **<0.001** |
| PWY-5920 | superpathway of heme biosynthesis from glycine | 1.44 | 0.98 to 1.90 | 0.0 | <0.001 | **<0.001** |
| HSERMETANA-PWY | L-methionine biosynthesis III | -0.48 | -0.64 to -0.33 | 0.0 | <0.001 | **<0.001** |
| PWY-7199 | pyrimidine deoxyribonucleosides salvage | -0.65 | -0.87 to -0.44 | 14.5 | <0.001 | **<0.001** |
| PWY-1269 | CMP 3 deoxy D manno octulosonate biosynthesis I | -0.57 | -0.75 to -0.38 | 0.0 | <0.001 | **<0.001** |
| PWY-5104 | L-isoleucine biosynthesis IV | -0.56 | -0.74 to -0.38 | 0.0 | <0.001 | **<0.001** |
| GLUCUROCAT-PWY | superpathway of beta D glucuronide and D glucuronate degradation | -0.66 | -0.88 to -0.44 | 11.5 | <0.001 | **<0.001** |
| GLYCOLYSIS | glycolysis I from glucose 6 phosphate | -0.38 | -0.50 to -0.25 | 0.0 | <0.001 | **<0.001** |
| PWY-7196 | superpathway of pyrimidine ribonucleosides salvage | -0.63 | -0.85 to -0.42 | 0.0 | <0.001 | **<0.001** |
| PWY-5100 | pyruvate fermentation to acetate and lactate II | -0.47 | -0.63 to -0.31 | 0.0 | <0.001 | **<0.001** |
| PWY-5484 | glycolysis II from fructose 6 phosphate | -0.37 | -0.50 to -0.24 | 0.0 | <0.001 | **<0.001** |
| PWY-821 | superpathway of sulfur amino acid biosynthesis Saccharomyces cerevisiae | 1.10 | 0.72 to 1.48 | 0.0 | <0.001 | **<0.001** |
| PWY-561 | superpathway of glyoxylate cycle and fatty acid degradation | 1.63 | 1.05 to 2.20 | 0.0 | <0.001 | **<0.001** |
| PWY3O-355 | stearate biosynthesis III fungi | 1.30 | 0.84 to 1.76 | 0.0 | <0.001 | **<0.001** |
| TCA | TCA cycle I prokaryotic | -0.35 | -0.48 to -0.22 | 0.0 | <0.001 | **<0.001** |
| PWY-5690 | TCA cycle II plants and fungi | -0.39 | -0.53 to -0.25 | 0.0 | <0.001 | **<0.001** |
| GALACTARDEG-PWY | D galactarate degradation I | 0.90 | 0.57 to 1.23 | 0.0 | <0.001 | **<0.001** |
| GLUCARGALACTSUPER-PWY | superpathway of D glucarate and D galactarate degradation | 0.90 | 0.57 to 1.23 | 0.0 | <0.001 | **<0.001** |
| METH-ACETATE-PWY | methanogenesis from acetate | -0.81 | -1.11 to -0.51 | 0.0 | <0.001 | **<0.001** |
| UDPNAGSYN-PWY | UDP N acetyl D glucosamine biosynthesis I | -0.42 | -0.57 to -0.26 | 0.0 | <0.001 | **<0.001** |
| PWY0-1241 | ADP L-glycero beta D manno heptose biosynthesis | -0.54 | -0.75 to -0.34 | 0.0 | <0.001 | **<0.001** |
| PWY0-1479 | tRNA processing | -0.39 | -0.54 to -0.24 | 0.0 | <0.001 | **<0.001** |
| PWY-3841 | folate transformations II | -0.59 | -0.82 to -0.37 | 25.1 | <0.001 | **<0.001** |
| PYRIDNUCSAL-PWY | NAD salvage pathway I | 1.01 | 0.62 to 1.40 | 0.0 | <0.001 | **<0.001** |
| PENTOSE-P-PWY | pentose phosphate pathway | -0.33 | -0.47 to -0.20 | 0.0 | <0.001 | **<0.001** |
| FUC-RHAMCAT-PWY | superpathway of fucose and rhamnose degradation | -0.39 | -0.55 to -0.24 | 0.0 | <0.001 | **<0.001** |
| PWY-6628 | superpathway of L-phenylalanine biosynthesis | 2.22 | 1.32 to 3.12 | 20.6 | <0.001 | **<0.001** |
| PWY-6859 | all trans farnesol biosynthesis | -0.55 | -0.77 to -0.33 | 0.0 | <0.001 | **<0.001** |
| PWY-5913 | TCA cycle VI obligate autotrophs | 0.58 | 0.34 to 0.81 | 0.0 | <0.001 | **<0.001** |
| ARGDEG-PWY | superpathway of L-arginine putrescine and 4 aminobutanoate degradation | 1.31 | 0.76 to 1.86 | 0.0 | <0.001 | **<0.001** |
| ORNARGDEG-PWY | superpathway of L-arginine and L-ornithine degradation | 1.31 | 0.76 to 1.86 | 0.0 | <0.001 | **<0.001** |
| PWY-5005 | biotin biosynthesis II | -1.07 | -1.51 to -0.62 | 0.0 | <0.001 | **<0.001** |
| PWY-5973 | cis vaccenate biosynthesis | -0.61 | -0.88 to -0.34 | 41.3 | <0.001 | **<0.001** |
| PWY66-389 | phytol degradation | 1.06 | 0.59 to 1.53 | 0.0 | <0.001 | **<0.001** |
| PWY0-881 | superpathway of fatty acid biosynthesis I E coli | 1.28 | 0.71 to 1.85 | 0.0 | <0.001 | **<0.001** |
| PWY-7663 | gondoate biosynthesis anaerobic | -0.60 | -0.87 to -0.33 | 41.3 | <0.001 | **<0.001** |
| PWY-5265 | peptidoglycan biosynthesis II staphylococci | 1.39 | 0.76 to 2.02 | 0.0 | <0.001 | **<0.001** |
| PWY-6608 | guanosine nucleotides degradation III | -0.28 | -0.41 to -0.15 | 0.0 | <0.001 | **<0.001** |
| ENTBACSYN-PWY | enterobactin biosynthesis | 1.45 | 0.78 to 2.13 | 0.0 | <0.001 | **<0.001** |
| P122-PWY | heterolactic fermentation | 1.10 | 0.58 to 1.63 | 0.0 | <0.001 | **<0.001** |
| PWY-6353 | purine nucleotides degradation II aerobic | -0.28 | -0.41 to -0.15 | 0.0 | <0.001 | **<0.001** |
| P162-PWY | L-glutamate degradation V via hydroxyglutarate | 1.18 | 0.61 to 1.74 | 0.0 | <0.001 | **<0.001** |
| P105-PWY | TCA cycle IV 2 oxoglutarate decarboxylase | 1.82 | 0.94 to 2.71 | 27.4 | <0.001 | **<0.001** |
| P108-PWY | pyruvate fermentation to propanoate I | -0.45 | -0.68 to -0.23 | 0.0 | <0.001 | **<0.001** |
| PWY-7117 | C4 photosynthetic carbon assimilation cycle PEPCK type | 0.45 | 0.23 to 0.67 | 0.0 | <0.001 | **<0.001** |
| P164-PWY | purine nucleobases degradation I anaerobic | -0.28 | -0.42 to -0.14 | 0.0 | <0.001 | **<0.001** |
| PWY-6470 | peptidoglycan biosynthesis V beta lactam resistance | -0.52 | -0.78 to -0.26 | 0.0 | <0.001 | **<0.001** |
| PWY-4981 | L-proline biosynthesis II from arginine | -0.34 | -0.51 to -0.17 | 0.0 | <0.001 | **<0.001** |
| FUCCAT-PWY | fucose degradation | -0.31 | -0.47 to -0.15 | 0.0 | <0.001 | **<0.001** |
| PWY-5659 | GDP mannose biosynthesis | -0.54 | -0.82 to -0.26 | 49.3 | <0.001 | **<0.001** |
| BIOTIN-BIOSYNTHESIS-PWY | biotin biosynthesis I | -0.30 | -0.46 to -0.15 | 0.0 | <0.001 | **<0.001** |
| GLUCARDEG-PWY | D glucarate degradation I | 1.00 | 0.48 to 1.52 | 18.7 | <0.001 | **<0.001** |
| NAGLIPASYN-PWY | lipid IVA biosynthesis | -0.65 | -0.98 to -0.31 | 30.8 | <0.001 | **<0.001** |
| PWY-5918 | superpathay of heme biosynthesis from glutamate | 0.51 | 0.24 to 0.78 | 0.0 | <0.001 | **<0.001** |
| PWY-241 | C4 photosynthetic carbon assimilation cycle NADP ME type | 0.41 | 0.19 to 0.63 | 0.0 | <0.001 | **<0.001** |
| CITRULBIO-PWY | L-citrulline biosynthesis | -0.46 | -0.71 to -0.21 | 23.9 | <0.001 | **<0.001** |
| PWY-5464 | superpathway of cytosolic glycolysis plants pyruvate dehydrogenase and TCA cycle | 0.70 | 0.32 to 1.09 | 0.0 | <0.001 | **<0.001** |
| PWY-7204 | pyridoxal 5 phosphate salvage II plants | 1.87 | 0.84 to 2.89 | 56.3 | <0.001 | **<0.001** |
| PWY-5677 | succinate fermentation to butanoate | 0.92 | 0.41 to 1.42 | 0.0 | <0.001 | **<0.001** |
| PWY-6606 | guanosine nucleotides degradation II | -0.24 | -0.38 to -0.11 | 0.0 | <0.001 | **<0.001** |
| ORNDEG-PWY | superpathway of ornithine degradation | 1.36 | 0.61 to 2.11 | 16.5 | <0.001 | **<0.001** |
| CENTFERM-PWY | pyruvate fermentation to butanoate | -0.76 | -1.18 to -0.34 | 41.0 | <0.001 | **<0.001** |
| PWY-6471 | peptidoglycan biosynthesis IV Enterococcus faecium | -0.46 | -0.72 to -0.20 | 0.0 | <0.001 | **0.001** |
| AST-PWY | L-arginine degradation II AST pathway | 1.19 | 0.51 to 1.87 | 29.6 | <0.001 | **0.001** |
| PWY-6590 | superpathway of Clostridium acetobutylicum acidogenic fermentation | -0.77 | -1.22 to -0.32 | 43.9 | <0.001 | **0.001** |
| SO4ASSIM-PWY | sulfate reduction I assimilatory | 0.58 | 0.24 to 0.91 | 0.0 | <0.001 | **0.001** |
| PWY-5188 | tetrapyrrole biosynthesis I from glutamate | -0.66 | -1.04 to -0.27 | 63.9 | <0.001 | **0.002** |
| FERMENTATION-PWY | mixed acid fermentation | 0.32 | 0.13 to 0.52 | 0.0 | 0.001 | **0.002** |
| SULFATE-CYS-PWY | superpathway of sulfate assimilation and cysteine biosynthesis | 0.54 | 0.21 to 0.87 | 0.0 | 0.001 | **0.002** |
| PWY-6803 | phosphatidylcholine acyl editing | 1.18 | 0.46 to 1.89 | 17.4 | 0.001 | **0.003** |
| PWY-7385 | 1 3 propanediol biosynthesis engineered | 1.54 | 0.60 to 2.49 | 40.5 | 0.001 | **0.003** |
| PWY-5136 | fatty acid beta oxidation II peroxisome | 0.31 | 0.12 to 0.50 | 0.0 | 0.001 | **0.003** |
| PWY-5345 | superpathway of L-methionine biosynthesis by sulfhydrylation | 0.51 | 0.19 to 0.84 | 0.0 | 0.002 | **0.004** |
| PWY-5189 | tetrapyrrole biosynthesis II from glycine | 0.50 | 0.18 to 0.82 | 0.0 | 0.002 | **0.004** |
| PWY-6519 | 8 amino 7 oxononanoate biosynthesis I | -0.25 | -0.41 to -0.09 | 0.0 | 0.002 | **0.004** |
| PWY0-845 | superpathway of pyridoxal 5 phosphate biosynthesis and salvage | -0.50 | -0.82 to -0.18 | 33.2 | 0.002 | **0.004** |
| ARGININE-SYN4-PWY | L-ornithine de novo biosynthesis | -0.73 | -1.20 to -0.25 | 65.4 | 0.003 | **0.005** |
| PWY-922 | mevalonate pathway I | 1.20 | 0.42 to 1.99 | 38.5 | 0.003 | **0.005** |
| GALACTUROCAT-PWY | D galacturonate degradation I | -0.55 | -0.92 to -0.19 | 46.7 | 0.003 | **0.005** |
| PWY-5860 | superpathway of demethylmenaquinol 6 biosynthesis I | 1.55 | 0.52 to 2.58 | 40.7 | 0.003 | **0.006** |
| GLUCOSE1PMETAB-PWY | glucose and glucose 1 phosphate degradation | 0.39 | 0.13 to 0.65 | 0.0 | 0.003 | **0.006** |
| PWY-5850 | superpathway of menaquinol 6 biosynthesis I | 1.65 | 0.53 to 2.77 | 42.4 | 0.004 | **0.007** |
| PWY-5896 | superpathway of menaquinol 10 biosynthesis | 1.65 | 0.53 to 2.77 | 42.4 | 0.004 | **0.007** |
| FAO-PWY | fatty acid beta oxidation I | 0.28 | 0.09 to 0.47 | 0.0 | 0.004 | **0.007** |
| PWY-1861 | formaldehyde assimilation II RuMP Cycle | -0.47 | -0.80 to -0.14 | 0.0 | 0.005 | **0.009** |
| PWY-5910 | superpathway of geranylgeranyldiphosphate biosynthesis I via mevalonate | 1.28 | 0.38 to 2.17 | 46.5 | 0.005 | **0.010** |
| PWY-4984 | urea cycle | -0.44 | -0.75 to -0.13 | 32.0 | 0.005 | **0.010** |
| PWY0-162 | superpathway of pyrimidine ribonucleotides de novo biosynthesis | -0.37 | -0.63 to -0.11 | 43.2 | 0.006 | **0.010** |
| PWY-5304 | superpathway of sulfur oxidation Acidianus ambivalens | -1.93 | -3.31 to -0.55 | 87.0 | 0.006 | **0.011** |
| PWY-6507 | 4 deoxy L-threo hex 4 enopyranuronate degradation | -0.52 | -0.90 to -0.13 | 46.1 | 0.008 | **0.014** |
| PWY-7328 | superpathway of UDP glucose derived O antigen building blocks biosynthesis | 0.33 | 0.09 to 0.58 | 0.0 | 0.008 | **0.015** |
| PYRIDOXSYN-PWY | pyridoxal 5 phosphate biosynthesis I | -0.49 | -0.86 to -0.12 | 38.8 | 0.009 | **0.016** |
| PWY0-1338 | polymyxin resistance | 0.61 | 0.15 to 1.07 | 1.7 | 0.010 | **0.017** |
| PPGPPMET-PWY | ppGpp biosynthesis | -0.39 | -0.70 to -0.09 | 8.5 | 0.011 | **0.019** |
| PWY-4702 | phytate degradation I | 1.50 | 0.33 to 2.66 | 64.1 | 0.012 | **0.020** |
| PWY-6531 | mannitol cycle | 0.39 | 0.08 to 0.70 | 0.0 | 0.015 | **0.025** |
| GLUCONEO-PWY | gluconeogenesis I | -0.25 | -0.46 to -0.05 | 26.8 | 0.017 | **0.028** |
| PWY-5004 | superpathway of L-citrulline metabolism | -0.60 | -1.10 to -0.10 | 0.0 | 0.018 | **0.030** |
| PWY-5791 | 1 4 dihydroxy 2 naphthoate biosynthesis II plants | 0.39 | 0.06 to 0.72 | 0.0 | 0.019 | **0.031** |
| PWY-5837 | 1 4 dihydroxy 2 naphthoate biosynthesis I | 0.39 | 0.06 to 0.72 | 0.0 | 0.019 | **0.031** |
| PWY66-398 | TCA cycle III animals | 0.51 | 0.08 to 0.94 | 0.0 | 0.019 | **0.032** |
| HEXITOLDEGSUPER-PWY | superpathway of hexitol degradation bacteria | -0.12 | -0.22 to -0.02 | 0.0 | 0.020 | **0.034** |
| PWY-6284 | superpathway of unsaturated fatty acids biosynthesis E coli | 0.48 | 0.07 to 0.89 | 0.0 | 0.021 | **0.035** |
| P461-PWY | hexitol fermentation to lactate formate ethanol and acetate | 0.20 | 0.03 to 0.37 | 0.0 | 0.024 | **0.039** |
| SALVADEHYPOX-PWY | adenosine nucleotides degradation II | -0.18 | -0.34 to -0.02 | 0.0 | 0.032 | **0.051** |
| PWY-5656 | mannosylglycerate biosynthesis I | 1.21 | 0.11 to 2.31 | 60.0 | 0.032 | **0.051** |
| PWY-6113 | superpathway of mycolate biosynthesis | 0.46 | 0.03 to 0.89 | 0.0 | 0.035 | **0.056** |
| PWY-6572 | chondroitin sulfate degradation I bacterial | -0.56 | -1.08 to -0.03 | 0.0 | 0.038 | **0.061** |
| FASYN-ELONG-PWY | fatty acid elongation saturated | -0.15 | -0.30 to -0.01 | 0.0 | 0.040 | **0.064** |
| PWY-5030 | L-histidine degradation III | -0.49 | -0.96 to -0.02 | 65.8 | 0.041 | **0.065** |
| PWY-5138 | unsaturated even numbered fatty acid beta oxidation | 0.39 | 0.01 to 0.76 | 0.0 | 0.043 | **0.069** |
| PWY-5384 | sucrose degradation IV sucrose phosphorylase | 0.22 | 0.01 to 0.43 | 0.0 | 0.044 | **0.069** |
| PWY-5861 | superpathway of demethylmenaquinol 8 biosynthesis | 0.36 | 0.00 to 0.73 | 0.9 | 0.049 | **0.077** |
| PWY-5863 | superpathway of phylloquinol biosynthesis | 0.32 | -0.00 to 0.64 | 0.0 | 0.050 | **0.079** |
| PWY0-1061 | superpathway of L-alanine biosynthesis | -0.61 | -1.23 to 0.00 | 45.6 | 0.051 | **0.080** |
| PWY-7211 | superpathway of pyrimidine deoxyribonucleotides de novo biosynthesis | -0.97 | -1.95 to 0.01 | 85.6 | 0.053 | **0.083** |
| PWY66-391 | fatty acid beta oxidation VI peroxisome | 0.51 | -0.02 to 1.03 | 0.0 | 0.060 | **0.092** |
| PWY-5989 | stearate biosynthesis II bacteria and plants | -0.14 | -0.28 to 0.01 | 0.0 | 0.061 | **0.093** |
| PWY-5367 | petroselinate biosynthesis | 0.38 | -0.02 to 0.78 | 0.0 | 0.061 | **0.093** |
| PWY-7288 | fatty acid beta oxidation peroxisome yeast | 0.48 | -0.02 to 0.98 | 0.0 | 0.061 | **0.093** |
| PWY-7315 | dTDP N acetylthomosamine biosynthesis | -0.32 | -0.67 to 0.02 | 0.0 | 0.063 | **0.096** |
| HEMESYN2-PWY | heme biosynthesis II anaerobic | -0.13 | -0.27 to 0.01 | 0.0 | 0.065 | **0.098** |
| PWY-5971 | palmitate biosynthesis II bacteria and plants | 0.42 | -0.03 to 0.86 | 0.0 | 0.066 | **0.100** |
| P125-PWY | superpathway of R R butanediol biosynthesis | 0.49 | -0.04 to 1.02 | 0.0 | 0.068 | **0.102** |
| ARG-POLYAMINE-SYN | superpathway of arginine and polyamine biosynthesis | -0.57 | -1.20 to 0.06 | 61.0 | 0.076 | **0.113** |
| PWY-4041 | gamma glutamyl cycle | -0.25 | -0.53 to 0.03 | 45.1 | 0.078 | **0.116** |
| PWY-5177 | glutaryl-CoA degradation | -0.91 | -1.94 to 0.12 | 87.9 | 0.084 | **0.125** |
| PWY-6143 | CMP pseudaminate biosynthesis | -0.74 | -1.58 to 0.11 | 20.9 | 0.087 | **0.128** |
| PWY-7210 | pyrimidine deoxyribonucleotides biosynthesis from CTP | -0.49 | -1.05 to 0.07 | 0.0 | 0.089 | **0.131** |
| PWY-5897 | superpathway of menaquinol 11 biosynthesis | 0.39 | -0.07 to 0.85 | 5.0 | 0.093 | **0.135** |
| PWY-5898 | superpathway of menaquinol 12 biosynthesis | 0.39 | -0.07 to 0.85 | 5.0 | 0.093 | **0.135** |
| PWY-5899 | superpathway of menaquinol 13 biosynthesis | 0.39 | -0.07 to 0.85 | 5.0 | 0.093 | **0.135** |
| PWY-7237 | myo chiro and scillo inositol degradation | -1.81 | -3.93 to 0.31 | 90.1 | 0.095 | **0.137** |
| PRPP-PWY | superpathway of histidine purine and pyrimidine biosynthesis | -0.94 | -2.05 to 0.17 | 88.2 | 0.097 | **0.139** |
| P161-PWY | acetylene degradation | 0.99 | -0.18 to 2.16 | 55.9 | 0.097 | **0.139** |
| PWY-7234 | inosine 5 phosphate biosynthesis III | -0.13 | -0.28 to 0.02 | 0.0 | 0.099 | **0.142** |
| P163-PWY | L-lysine fermentation to acetate and butanoate | 0.44 | -0.09 to 0.96 | 0.0 | 0.101 | **0.144** |
| POLYAMSYN-PWY | superpathway of polyamine biosynthesis I | -0.53 | -1.17 to 0.11 | 62.6 | 0.102 | **0.144** |
| GLCMANNANAUT-PWY | superpathway of N acetylglucosamine N acetylmannosamine and N acetylneuraminate degradation | -0.40 | -0.88 to 0.08 | 69.0 | 0.106 | **0.149** |
| METHGLYUT-PWY | superpathway of methylglyoxal degradation | 0.23 | -0.05 to 0.51 | 0.0 | 0.108 | **0.151** |
| PWY-5840 | superpathway of menaquinol 7 biosynthesis | 0.72 | -0.16 to 1.60 | 29.9 | 0.109 | **0.152** |
| NAD-BIOSYNTHESIS-II | NAD salvage pathway II | -0.25 | -0.55 to 0.06 | 0.0 | 0.113 | **0.157** |
| PWY-7664 | oleate biosynthesis IV anaerobic | -0.12 | -0.27 to 0.03 | 0.0 | 0.113 | **0.157** |
| PWY4LZ-257 | superpathway of fermentation Chlamydomonas reinhardtii | 0.98 | -0.28 to 2.24 | 58.6 | 0.126 | **0.175** |
| PWY-5723 | Rubisco shunt | 1.21 | -0.35 to 2.77 | 66.1 | 0.128 | **0.177** |
| PWY0-1297 | superpathway of purine deoxyribonucleosides degradation | 0.18 | -0.06 to 0.42 | 28.0 | 0.134 | **0.184** |
| PWYG-321 | mycolate biosynthesis | -0.11 | -0.26 to 0.04 | 0.0 | 0.136 | **0.186** |
| PWY-5838 | superpathway of menaquinol 8 biosynthesis I | 0.38 | -0.13 to 0.89 | 7.6 | 0.141 | **0.192** |
| HISDEG-PWY | L-histidine degradation I | -0.41 | -0.99 to 0.16 | 78.9 | 0.162 | **0.219** |
| PWY-6282 | palmitoleate biosynthesis I from 5Z dodec 5 enoate | -0.10 | -0.25 to 0.05 | 0.0 | 0.175 | **0.237** |
| PWY-7332 | superpathway of UDP N acetylglucosamine derived O antigen building blocks biosynthesis | -0.44 | -1.07 to 0.20 | 0.0 | 0.177 | **0.239** |
| PWY-6901 | superpathway of glucose and xylose degradation | -0.18 | -0.45 to 0.09 | 48.4 | 0.184 | **0.246** |
| PWY-7209 | superpathway of pyrimidine ribonucleosides degradation | 0.68 | -0.32 to 1.67 | 30.5 | 0.184 | **0.246** |
| PWY-5347 | superpathway of L-methionine biosynthesis transsulfuration | -0.39 | -0.96 to 0.19 | 85.3 | 0.188 | **0.250** |
| Coef., rma coefficient (positive = higher in stroke); CI, confidence interval; I², between-study heterogeneity; q, FDR-adjusted p-value. Bold: q < 0.25. | | | | | | |

**Supplementary table 3 Meta-analysis of associations between microbial taxa and stroke risk factors**

|  | | **Age (≥65)** | | **Sex (male)** | | **Hypertension** | | **≥2 risk factors** | | **≥3 risk factors** | |
| --- | --- | --- | --- | --- | --- | --- | --- | --- | --- | --- | --- |
| **Taxon** | **Method** | **Coef.** | **q** | **Coef.** | **q** | **Coef.** | **q** | **Coef.** | **q** | **Coef.** | **q** |
| *Alistipes* | 16S | – | – | – | – | – | – | – | – | 1.62 | 0.133 |
| *Anaerobutyricum* | 16S | – | – | – | – | – | – | -0.96 | 0.232 | – | – |
| *CAG-177* | 16S | 1.79 | 0.148 | – | – | – | – | – | – | – | – |
| *Clostridium_AQ* | 16S | – | – | -1.68 | 0.110 | – | – | – | – | – | – |
| *Copromonas* | 16S | -2.38 | 0.018 | – | – | – | – | -1.90 | 0.232 | – | – |
| *Cryptobacteroides* | 16S | – | – | 2.67 | 0.003 | – | – | – | – | – | – |
| *Dorea* | 16S | -1.12 | 0.245 | – | – | – | – | – | – | – | – |
| *Methanobrevibacter_A* | 16S | 1.51 | 0.245 | – | – | – | – | – | – | – | – |
| *Pauljensenia* | 16S | – | – | – | – | 2.92 | 0.078 | – | – | – | – |
| *PeH17* | 16S | 2.91 | 0.148 | – | – | – | – | – | – | – | – |
| *Phil1* | 16S | 2.17 | 0.148 | – | – | – | – | – | – | – | – |
| *Prevotella* | 16S | -0.47 | 0.182 | – | – | – | – | – | – | – | – |
| *Schaedlerella* | 16S | – | – | – | – | – | – | -1.32 | 0.232 | – | – |
| *Tidjanibacter* | 16S | 2.44 | 0.230 | – | – | – | – | – | – | – | – |
| *UBA1685* | 16S | 3.42 | 0.018 | – | – | – | – | – | – | – | – |
| *UMGS1491* | 16S | 3.44 | 0.031 | – | – | – | – | – | – | – | – |
| *unknown_Clostridiaceae* | 16S | 3.61 | 0.148 | – | – | – | – | – | – | – | – |
| *unknown_Eggerthellaceae* | 16S | – | – | 2.03 | 0.110 | – | – | – | – | – | – |
| *unknown_Microbacteriaceae* | 16S | – | – | 2.86 | 0.001 | – | – | – | – | – | – |
| *Acidaminococcus intestini* | Shotgun | -3.06 | 0.048 | – | – | – | – | – | – | – | – |
| *Actinomyces oris* | Shotgun | – | – | -1.24 | 0.203 | – | – | – | – | – | – |
| *Agathobacter faecis* | Shotgun | – | – | 2.17 | 0.072 | – | – | – | – | – | – |
| *Agathobaculum butyriciproducens* | Shotgun | – | – | 1.30 | 0.183 | – | – | – | – | – | – |
| *Alistipes onderdonkii* | Shotgun | – | – | -1.48 | 0.203 | – | – | – | – | – | – |
| *Anaerotruncus colihominis* | Shotgun | -3.11 | 0.043 | -2.07 | 0.052 | – | – | – | – | – | – |
| *Bifidobacterium dentium* | Shotgun | 2.65 | 0.048 | – | – | – | – | – | – | – | – |
| *Bifidobacterium longum* | Shotgun | – | – | 1.70 | 0.242 | – | – | – | – | – | – |
| *Blautia hansenii* | Shotgun | – | – | -0.89 | 0.183 | – | – | – | – | – | – |
| *Blautia producta* | Shotgun | – | – | -1.45 | 0.097 | – | – | – | – | – | – |
| *Blautia_A caecimuris* | Shotgun | – | – | -1.97 | 0.089 | – | – | – | – | – | – |
| *Clostridium perfringens* | Shotgun | 1.97 | 0.048 | – | – | – | – | 1.53 | 0.070 | – | – |
| *Clostridium_AP scindens* | Shotgun | – | – | -1.19 | 0.214 | – | – | – | – | – | – |
| *Clostridium_AQ innocuum* | Shotgun | – | – | -2.42 | 0.242 | – | – | – | – | – | – |
| *Clostridium_Q symbiosum* | Shotgun | – | – | -2.97 | 0.008 | – | – | – | – | – | – |
| *Coprococcus eutactus_A* | Shotgun | – | – | 2.31 | 0.083 | – | – | – | – | – | – |
| *Eggerthella lenta* | Shotgun | – | – | -2.59 | 0.016 | – | – | – | – | – | – |
| *Eisenbergiella porci* | Shotgun | – | – | -2.79 | 0.072 | – | – | – | – | – | – |
| *Enterocloster aldenensis* | Shotgun | – | – | -1.63 | 0.037 | – | – | – | – | – | – |
| *Enterocloster bolteae* | Shotgun | – | – | -2.31 | 0.022 | – | – | – | – | – | – |
| *Enterocloster citroniae* | Shotgun | – | – | -1.91 | 0.052 | – | – | – | – | – | – |
| *Enterocloster clostridioformis* | Shotgun | – | – | -1.61 | 0.242 | – | – | – | – | – | – |
| *Erysipelatoclostridium ramosum* | Shotgun | – | – | -2.85 | 0.016 | – | – | – | – | – | – |
| *Faecalimonas phoceensis* | Shotgun | -1.70 | 0.136 | – | – | – | – | – | – | – | – |
| *Faecousia sp000434635* | Shotgun | – | – | 1.86 | 0.199 | – | – | – | – | – | – |
| *Flavonifractor plautii* | Shotgun | – | – | -1.76 | 0.071 | – | – | – | – | – | – |
| *Gemmiger formicilis* | Shotgun | – | – | 2.02 | 0.052 | – | – | – | – | – | – |
| *Gordonibacter pamelaeae* | Shotgun | – | – | -1.56 | 0.052 | – | – | – | – | – | – |
| *Hungatella_A hathewayi_A* | Shotgun | – | – | -2.46 | 0.022 | – | – | – | – | – | – |
| *Lachnospira rogosae_A* | Shotgun | -2.93 | 0.164 | – | – | – | – | – | – | – | – |
| *Lachnospira sp000437735* | Shotgun | – | – | 3.05 | 0.056 | – | – | – | – | – | – |
| *Longibaculum muris* | Shotgun | – | – | -2.48 | 0.016 | – | – | – | – | – | – |
| *Ruminococcus_D bicirculans* | Shotgun | – | – | 1.95 | 0.183 | – | – | – | – | – | – |
| *Ruthenibacterium lactatiformans* | Shotgun | – | – | -1.06 | 0.022 | – | – | – | – | – | – |
| *Slackia_A isoflavoniconvertens* | Shotgun | – | – | 2.61 | 0.037 | – | – | – | – | – | – |
| *Streptococcus oralis* | Shotgun | 1.30 | 0.164 | – | – | – | – | – | – | – | – |
| Coef., pooled MaAsLin2 coefficient (positive = higher in elderly, male, hypertension or higher risk-factor burden); q, FDR-adjusted p-value. Only associations with q < 0.25 are shown; –, not significant or not tested. No associations passed this threshold for diabetes or obesity. | | | | | | | | | | | |

Supplementary table 4 Unadjusted and covariate-adjusted MetaCyc pathway associations with outcome (mRS 90-day)

|  | | **Unadjusted** | | | | **Adjusted** | | | |
| --- | --- | --- | --- | --- | --- | --- | --- | --- | --- |
| **MetaCyc ID** | **Pathway** | **Coef.** | **SE** | **p** | **q** | **Coef.** | **SE** | **p** | **q** |
| PWY-4722 | creatinine degradation II | 1.07 | 0.28 | <0.001 | **0.064** | 1.17 | 0.31 | <0.001 | **0.095** |
| PWY-7200 | superpathway of pyrimidine deoxyribonucleoside salvage | 1.11 | 0.39 | 0.005 | **0.110** | 1.12 | 0.44 | 0.012 | 1.000 |
| PWY-5690 | TCA cycle II plants and fungi | -0.27 | 0.09 | 0.002 | **0.110** | -0.24 | 0.10 | 0.014 | 1.000 |
| TCA | TCA cycle I prokaryotic | -0.21 | 0.07 | 0.005 | **0.110** | -0.20 | 0.08 | 0.016 | 1.000 |
| PWY-7399 | methylphosphonate degradation II | 0.61 | 0.24 | 0.012 | **0.110** | 0.59 | 0.26 | 0.025 | 1.000 |
| PWY-7031 | protein N glycosylation bacterial | 0.60 | 0.30 | 0.050 | **0.165** | 0.75 | 0.34 | 0.030 | 1.000 |
| PWY-7294 | xylose degradation IV | 0.80 | 0.30 | 0.010 | **0.110** | 0.73 | 0.34 | 0.034 | 1.000 |
| PWY0-1479 | tRNA processing | -0.24 | 0.10 | 0.012 | **0.110** | -0.20 | 0.11 | 0.063 | 1.000 |
| PWY-6470 | peptidoglycan biosynthesis V beta lactam resistance | -0.44 | 0.14 | 0.002 | **0.110** | -0.27 | 0.15 | 0.074 | 1.000 |
| PWY-3781 | aerobic respiration I cytochrome c | 0.64 | 0.36 | 0.081 | **0.216** | 0.72 | 0.41 | 0.079 | 1.000 |
| PWY-6507 | 4 deoxy L threo hex 4 enopyranuronate degradation | -0.28 | 0.11 | 0.016 | **0.117** | -0.22 | 0.13 | 0.089 | 1.000 |
| NAD-BIOSYNTHESIS-II | NAD salvage pathway II | -0.40 | 0.17 | 0.020 | **0.121** | -0.32 | 0.19 | 0.097 | 1.000 |
| PWY-5392 | reductive TCA cycle II | 0.72 | 0.32 | 0.025 | **0.121** | 0.56 | 0.35 | 0.112 | 1.000 |
| PWY-6549 | L glutamine biosynthesis III | -0.28 | 0.09 | 0.003 | **0.110** | -0.16 | 0.10 | 0.115 | 1.000 |
| PWY-5030 | L histidine degradation III | -0.33 | 0.17 | 0.046 | **0.159** | -0.29 | 0.19 | 0.121 | 1.000 |
| PWY-5004 | superpathway of L citrulline metabolism | -0.57 | 0.33 | 0.091 | **0.227** | -0.58 | 0.38 | 0.125 | 1.000 |
| PWY-7409 | phospholipid remodeling phosphatidylethanolamine yeast | 0.84 | 0.32 | 0.009 | **0.110** | 0.53 | 0.35 | 0.138 | 1.000 |
| PWY-5692 | allantoin degradation to glyoxylate II | 0.35 | 0.20 | 0.087 | **0.221** | 0.33 | 0.23 | 0.148 | 1.000 |
| URDEGR-PWY | superpathway of allantoin degradation in plants | 0.35 | 0.20 | 0.087 | **0.221** | 0.33 | 0.23 | 0.148 | 1.000 |
| PWY-7199 | pyrimidine deoxyribonucleosides salvage | -0.32 | 0.12 | 0.007 | **0.110** | -0.19 | 0.13 | 0.149 | 1.000 |
| PWY-6609 | adenine and adenosine salvage III | -0.33 | 0.11 | 0.005 | **0.110** | -0.18 | 0.13 | 0.152 | 1.000 |
| PWY-5505 | L glutamate and L glutamine biosynthesis | -0.32 | 0.12 | 0.007 | **0.110** | -0.19 | 0.13 | 0.159 | 1.000 |
| PWY-5177 | glutaryl CoA degradation | -0.22 | 0.12 | 0.062 | **0.181** | -0.18 | 0.13 | 0.165 | 1.000 |
| PWY-6703 | preQ0 biosynthesis | -0.29 | 0.11 | 0.009 | **0.110** | -0.16 | 0.12 | 0.171 | 1.000 |
| PWY-5154 | L arginine biosynthesis III via N acetyl L citrulline | -0.21 | 0.10 | 0.044 | **0.155** | -0.15 | 0.12 | 0.185 | 1.000 |
| PWY-6700 | queuosine biosynthesis | -0.34 | 0.12 | 0.004 | **0.110** | -0.17 | 0.13 | 0.186 | 1.000 |
| GALACT-GLUCUROCAT-PWY | superpathway of hexuronide and hexuronate degradation | -0.24 | 0.11 | 0.037 | **0.138** | -0.17 | 0.13 | 0.186 | 1.000 |
| POLYAMINSYN3-PWY | superpathway of polyamine biosynthesis II | -0.48 | 0.25 | 0.057 | **0.176** | -0.37 | 0.28 | 0.187 | 1.000 |
| PWY-621 | sucrose degradation III sucrose invertase | -0.27 | 0.10 | 0.008 | **0.110** | -0.14 | 0.11 | 0.188 | 1.000 |
| PWY-7383 | anaerobic energy metabolism invertebrates cytosol | -0.24 | 0.14 | 0.084 | **0.220** | -0.21 | 0.16 | 0.190 | 1.000 |
| THISYN-PWY | superpathway of thiamin diphosphate biosynthesis I | -0.24 | 0.10 | 0.015 | **0.114** | -0.14 | 0.11 | 0.190 | 1.000 |
| CENTFERM-PWY | pyruvate fermentation to butanoate | -0.30 | 0.14 | 0.031 | **0.127** | -0.20 | 0.15 | 0.200 | 1.000 |
| PWY-6590 | superpathway of Clostridium acetobutylicum acidogenic fermentation | -0.29 | 0.14 | 0.033 | **0.127** | -0.19 | 0.15 | 0.217 | 1.000 |
| PWY-6545 | pyrimidine deoxyribonucleotides de novo biosynthesis III | -0.31 | 0.11 | 0.005 | **0.110** | -0.14 | 0.12 | 0.227 | 1.000 |
| GALACTUROCAT-PWY | D galacturonate degradation I | -0.26 | 0.12 | 0.029 | **0.127** | -0.16 | 0.13 | 0.227 | 1.000 |
| PWY0-1296 | purine ribonucleosides degradation | -0.30 | 0.11 | 0.008 | **0.110** | -0.15 | 0.12 | 0.228 | 1.000 |
| PANTO-PWY | phosphopantothenate biosynthesis I | -0.27 | 0.10 | 0.010 | **0.110** | -0.14 | 0.11 | 0.234 | 1.000 |
| PWY-5747 | 2 methylcitrate cycle II | 0.69 | 0.29 | 0.018 | **0.120** | 0.38 | 0.32 | 0.235 | 1.000 |
| PWY66-399 | gluconeogenesis III | -0.22 | 0.11 | 0.052 | **0.168** | -0.15 | 0.12 | 0.235 | 1.000 |
| GLUCUROCAT-PWY | superpathway of beta D glucuronide and D glucuronate degradation | -0.26 | 0.13 | 0.039 | **0.138** | -0.16 | 0.14 | 0.246 | 1.000 |
| PWY-6168 | flavin biosynthesis III fungi | -0.29 | 0.11 | 0.007 | **0.110** | -0.13 | 0.11 | 0.266 | 1.000 |
| ARO-PWY | chorismate biosynthesis I | -0.31 | 0.11 | 0.006 | **0.110** | -0.13 | 0.12 | 0.270 | 1.000 |
| P221-PWY | octane oxidation | 0.52 | 0.30 | 0.092 | **0.227** | 0.37 | 0.34 | 0.272 | 1.000 |
| PWY-7242 | D fructuronate degradation | -0.26 | 0.13 | 0.048 | **0.162** | -0.16 | 0.15 | 0.275 | 1.000 |
| PWY-6163 | chorismate biosynthesis from 3 dehydroquinate | -0.31 | 0.11 | 0.006 | **0.110** | -0.13 | 0.12 | 0.280 | 1.000 |
| PANTOSYN-PWY | pantothenate and coenzyme A biosynthesis I | -0.28 | 0.11 | 0.010 | **0.110** | -0.13 | 0.12 | 0.282 | 1.000 |
| RIBOSYN2-PWY | flavin biosynthesis I bacteria and plants | -0.29 | 0.11 | 0.010 | **0.110** | -0.13 | 0.12 | 0.283 | 1.000 |
| PWY-5656 | mannosylglycerate biosynthesis I | 0.72 | 0.33 | 0.033 | **0.127** | 0.40 | 0.37 | 0.287 | 1.000 |
| DTDPRHAMSYN-PWY | dTDP L rhamnose biosynthesis I | -0.33 | 0.12 | 0.005 | **0.110** | -0.13 | 0.13 | 0.295 | 1.000 |
| PWY-7446 | sulfoglycolysis | 0.69 | 0.31 | 0.029 | **0.127** | 0.37 | 0.35 | 0.297 | 1.000 |
| COMPLETE-ARO-PWY | superpathway of aromatic amino acid biosynthesis | -0.30 | 0.11 | 0.007 | **0.110** | -0.12 | 0.12 | 0.301 | 1.000 |
| RHAMCAT-PWY | L rhamnose degradation I | -0.18 | 0.10 | 0.091 | **0.227** | -0.12 | 0.12 | 0.302 | 1.000 |
| TRNA-CHARGING-PWY | tRNA charging | -0.29 | 0.11 | 0.010 | **0.110** | -0.13 | 0.12 | 0.302 | 1.000 |
| PWY-1042 | glycolysis IV plant cytosol | -0.29 | 0.11 | 0.007 | **0.110** | -0.12 | 0.12 | 0.308 | 1.000 |
| HISTSYN-PWY | L histidine biosynthesis | -0.30 | 0.11 | 0.008 | **0.110** | -0.12 | 0.12 | 0.310 | 1.000 |
| PWY-6737 | starch degradation V | -0.29 | 0.11 | 0.012 | **0.110** | -0.13 | 0.12 | 0.315 | 1.000 |
| PWY-7539 | 6 hydroxymethyl dihydropterin diphosphate biosynthesis III Chlamydia | -0.21 | 0.11 | 0.062 | **0.181** | -0.12 | 0.12 | 0.322 | 1.000 |
| PWY-5686 | UMP biosynthesis | -0.29 | 0.11 | 0.010 | **0.110** | -0.12 | 0.12 | 0.327 | 1.000 |
| HSERMETANA-PWY | L methionine biosynthesis III | -0.30 | 0.11 | 0.008 | **0.110** | -0.12 | 0.12 | 0.329 | 1.000 |
| PWY-7357 | thiamin formation from pyrithiamine and oxythiamine yeast | -0.32 | 0.11 | 0.006 | **0.110** | -0.12 | 0.12 | 0.331 | 1.000 |
| PWY-6147 | 6 hydroxymethyl dihydropterin diphosphate biosynthesis I | -0.20 | 0.11 | 0.067 | **0.190** | -0.12 | 0.12 | 0.337 | 1.000 |
| PWY-7219 | adenosine ribonucleotides de novo biosynthesis | -0.27 | 0.11 | 0.014 | **0.114** | -0.11 | 0.12 | 0.349 | 1.000 |
| PWY-3841 | folate transformations II | -0.28 | 0.12 | 0.017 | **0.117** | -0.12 | 0.13 | 0.356 | 1.000 |
| ILEUSYN-PWY | L isoleucine biosynthesis I from threonine | -0.26 | 0.10 | 0.013 | **0.110** | -0.10 | 0.11 | 0.357 | 1.000 |
| VALSYN-PWY | L valine biosynthesis | -0.26 | 0.10 | 0.013 | **0.110** | -0.10 | 0.11 | 0.357 | 1.000 |
| GLUTORN-PWY | L ornithine biosynthesis | -0.29 | 0.11 | 0.009 | **0.110** | -0.11 | 0.12 | 0.364 | 1.000 |
| PWY-6385 | peptidoglycan biosynthesis III mycobacteria | -0.27 | 0.11 | 0.015 | **0.114** | -0.11 | 0.12 | 0.367 | 1.000 |
| PWY0-42 | 2 methylcitrate cycle I | 0.68 | 0.32 | 0.036 | **0.137** | 0.32 | 0.36 | 0.370 | 1.000 |
| PEPTIDOGLYCANSYN-PWY | peptidoglycan biosynthesis I meso diaminopimelate containing | -0.28 | 0.11 | 0.013 | **0.110** | -0.11 | 0.12 | 0.371 | 1.000 |
| GALACTARDEG-PWY | D galactarate degradation I | 0.51 | 0.21 | 0.016 | **0.117** | 0.20 | 0.23 | 0.373 | 1.000 |
| GLUCARGALACTSUPER-PWY | superpathway of D glucarate and D galactarate degradation | 0.51 | 0.21 | 0.016 | **0.117** | 0.20 | 0.23 | 0.373 | 1.000 |
| KETOGLUCONMET-PWY | ketogluconate metabolism | 0.56 | 0.32 | 0.083 | **0.220** | 0.32 | 0.36 | 0.376 | 1.000 |
| PWY-6387 | UDP N acetylmuramoyl pentapeptide biosynthesis I meso diaminopimelate containing | -0.28 | 0.11 | 0.013 | **0.110** | -0.11 | 0.12 | 0.378 | 1.000 |
| PWY-7400 | L arginine biosynthesis IV archaebacteria | -0.29 | 0.11 | 0.012 | **0.110** | -0.11 | 0.12 | 0.379 | 1.000 |
| ARGSYN-PWY | L arginine biosynthesis I via L ornithine | -0.29 | 0.11 | 0.012 | **0.110** | -0.11 | 0.12 | 0.381 | 1.000 |
| PWY-6386 | UDP N acetylmuramoyl pentapeptide biosynthesis II lysine containing | -0.29 | 0.11 | 0.012 | **0.110** | -0.11 | 0.12 | 0.384 | 1.000 |
| PWY-5695 | urate biosynthesis inosine 5 phosphate degradation | -0.23 | 0.10 | 0.020 | **0.121** | -0.09 | 0.11 | 0.390 | 1.000 |
| COA-PWY-1 | coenzyme A biosynthesis II mammalian | -0.29 | 0.11 | 0.013 | **0.110** | -0.11 | 0.12 | 0.390 | 1.000 |
| PWY-7204 | pyridoxal 5 phosphate salvage II plants | 0.64 | 0.34 | 0.059 | **0.180** | 0.32 | 0.38 | 0.396 | 1.000 |
| P161-PWY | acetylene degradation | 0.29 | 0.14 | 0.037 | **0.138** | 0.13 | 0.15 | 0.399 | 1.000 |
| ARGSYNBSUB-PWY | L arginine biosynthesis II acetyl cycle | -0.29 | 0.12 | 0.014 | **0.111** | -0.11 | 0.13 | 0.400 | 1.000 |
| TRPSYN-PWY | L tryptophan biosynthesis | -0.29 | 0.11 | 0.009 | **0.110** | -0.10 | 0.12 | 0.407 | 1.000 |
| PWY0-1319 | CDP diacylglycerol biosynthesis II | -0.25 | 0.11 | 0.023 | **0.121** | -0.10 | 0.12 | 0.409 | 1.000 |
| PWY-5667 | CDP diacylglycerol biosynthesis I | -0.25 | 0.11 | 0.023 | **0.121** | -0.10 | 0.12 | 0.409 | 1.000 |
| PWY-7196 | superpathway of pyrimidine ribonucleosides salvage | -0.31 | 0.15 | 0.033 | **0.127** | -0.13 | 0.16 | 0.410 | 1.000 |
| PWY-5104 | L isoleucine biosynthesis IV | -0.25 | 0.12 | 0.049 | **0.164** | -0.11 | 0.14 | 0.415 | 1.000 |
| PWY-4242 | pantothenate and coenzyme A biosynthesis III | -0.28 | 0.12 | 0.016 | **0.117** | -0.10 | 0.12 | 0.417 | 1.000 |
| BRANCHED-CHAIN-AA-SYN-PWY | superpathway of branched amino acid biosynthesis | -0.27 | 0.10 | 0.012 | **0.110** | -0.09 | 0.11 | 0.421 | 1.000 |
| PWY-6151 | S adenosyl L methionine cycle I | -0.31 | 0.12 | 0.010 | **0.110** | -0.10 | 0.13 | 0.423 | 1.000 |
| GLUCONEO-PWY | gluconeogenesis I | -0.16 | 0.08 | 0.038 | **0.138** | -0.07 | 0.09 | 0.423 | 1.000 |
| COA-PWY | coenzyme A biosynthesis I | -0.27 | 0.11 | 0.019 | **0.120** | -0.10 | 0.12 | 0.440 | 1.000 |
| PWY-7208 | superpathway of pyrimidine nucleobases salvage | -0.23 | 0.10 | 0.018 | **0.119** | -0.08 | 0.10 | 0.442 | 1.000 |
| X1CMET2-PWY | N10 formyl tetrahydrofolate biosynthesis | -0.26 | 0.11 | 0.021 | **0.121** | -0.09 | 0.12 | 0.446 | 1.000 |
| PWY-7221 | guanosine ribonucleotides de novo biosynthesis | -0.26 | 0.11 | 0.019 | **0.120** | -0.09 | 0.12 | 0.447 | 1.000 |
| PWY-5103 | L isoleucine biosynthesis III | -0.27 | 0.10 | 0.012 | **0.110** | -0.09 | 0.11 | 0.447 | 1.000 |
| CALVIN-PWY | Calvin Benson Bassham cycle | -0.25 | 0.10 | 0.010 | **0.110** | -0.08 | 0.11 | 0.450 | 1.000 |
| PWY-7111 | pyruvate fermentation to isobutanol engineered | -0.23 | 0.10 | 0.025 | **0.121** | -0.08 | 0.11 | 0.458 | 1.000 |
| PHOSLIPSYN-PWY | superpathway of phospholipid biosynthesis I bacteria | -0.18 | 0.09 | 0.052 | **0.168** | -0.07 | 0.10 | 0.473 | 1.000 |
| PWY-5097 | L lysine biosynthesis VI | -0.25 | 0.11 | 0.023 | **0.121** | -0.09 | 0.12 | 0.474 | 1.000 |
| PWY-6892 | thiazole biosynthesis I E coli | -0.22 | 0.10 | 0.037 | **0.138** | -0.08 | 0.11 | 0.474 | 1.000 |
| GLYCOGENSYNTH-PWY | glycogen biosynthesis I from ADP D Glucose | -0.29 | 0.11 | 0.010 | **0.110** | -0.09 | 0.12 | 0.476 | 1.000 |
| PWY-841 | superpathway of purine nucleotides de novo biosynthesis I | -0.22 | 0.09 | 0.022 | **0.121** | -0.07 | 0.10 | 0.477 | 1.000 |
| PWY-724 | superpathway of L lysine L threonine and L methionine biosynthesis II | -0.25 | 0.11 | 0.023 | **0.121** | -0.08 | 0.12 | 0.480 | 1.000 |
| PWY-7282 | 4 amino 2 methyl 5 phosphomethylpyrimidine biosynthesis yeast | -0.17 | 0.10 | 0.092 | **0.227** | -0.08 | 0.11 | 0.481 | 1.000 |
| PWY-4984 | urea cycle | -0.25 | 0.15 | 0.102 | **0.239** | -0.12 | 0.17 | 0.482 | 1.000 |
| PWY-7197 | pyrimidine deoxyribonucleotide phosphorylation | -0.21 | 0.09 | 0.024 | **0.121** | -0.07 | 0.10 | 0.498 | 1.000 |
| PWY-7228 | superpathway of guanosine nucleotides de novo biosynthesis I | -0.20 | 0.09 | 0.031 | **0.127** | -0.07 | 0.10 | 0.503 | 1.000 |
| PWY-6125 | superpathway of guanosine nucleotides de novo biosynthesis II | -0.21 | 0.09 | 0.027 | **0.123** | -0.06 | 0.10 | 0.515 | 1.000 |
| PWY4LZ-257 | superpathway of fermentation Chlamydomonas reinhardtii | 0.24 | 0.13 | 0.059 | **0.180** | 0.09 | 0.14 | 0.516 | 1.000 |
| PWY-6122 | 5 aminoimidazole ribonucleotide biosynthesis II | -0.25 | 0.11 | 0.022 | **0.121** | -0.07 | 0.12 | 0.523 | 1.000 |
| PWY-6277 | superpathway of 5 aminoimidazole ribonucleotide biosynthesis | -0.25 | 0.11 | 0.022 | **0.121** | -0.07 | 0.12 | 0.523 | 1.000 |
| PWY-6305 | putrescine biosynthesis IV | -0.19 | 0.10 | 0.072 | **0.198** | -0.07 | 0.11 | 0.531 | 1.000 |
| PWY-7237 | myo chiro and scillo inositol degradation | -0.35 | 0.20 | 0.083 | **0.220** | -0.14 | 0.22 | 0.533 | 1.000 |
| DENOVOPURINE2-PWY | superpathway of purine nucleotides de novo biosynthesis II | -0.21 | 0.09 | 0.024 | **0.121** | -0.06 | 0.10 | 0.534 | 1.000 |
| PWY0-1533 | methylphosphonate degradation I | 0.48 | 0.28 | 0.095 | **0.229** | 0.19 | 0.31 | 0.541 | 1.000 |
| PWY-7229 | superpathway of adenosine nucleotides de novo biosynthesis I | -0.22 | 0.10 | 0.025 | **0.121** | -0.07 | 0.11 | 0.542 | 1.000 |
| PWY-7184 | pyrimidine deoxyribonucleotides de novo biosynthesis I | -0.20 | 0.09 | 0.031 | **0.127** | -0.06 | 0.10 | 0.550 | 1.000 |
| PWY-6126 | superpathway of adenosine nucleotides de novo biosynthesis II | -0.23 | 0.10 | 0.024 | **0.121** | -0.06 | 0.11 | 0.554 | 1.000 |
| PWY-6124 | inosine 5 phosphate biosynthesis II | -0.23 | 0.11 | 0.032 | **0.127** | -0.07 | 0.12 | 0.554 | 1.000 |
| GLUCARDEG-PWY | D glucarate degradation I | 0.39 | 0.20 | 0.049 | **0.164** | 0.13 | 0.21 | 0.555 | 1.000 |
| PWY-6123 | inosine 5 phosphate biosynthesis I | -0.23 | 0.11 | 0.032 | **0.127** | -0.07 | 0.12 | 0.555 | 1.000 |
| PWY0-166 | superpathway of pyrimidine deoxyribonucleotides de novo biosynthesis E coli | -0.21 | 0.09 | 0.024 | **0.121** | -0.06 | 0.10 | 0.559 | 1.000 |
| PWY-6897 | thiamin salvage II | -0.23 | 0.10 | 0.023 | **0.121** | -0.06 | 0.11 | 0.569 | 1.000 |
| THISYNARA-PWY | superpathway of thiamin diphosphate biosynthesis III eukaryotes | -0.24 | 0.11 | 0.031 | **0.127** | -0.07 | 0.12 | 0.570 | 1.000 |
| COBALSYN-PWY | adenosylcobalamin salvage from cobinamide I | -0.26 | 0.11 | 0.017 | **0.117** | -0.06 | 0.11 | 0.579 | 1.000 |
| PWY-6121 | 5 aminoimidazole ribonucleotide biosynthesis I | -0.24 | 0.11 | 0.029 | **0.127** | -0.06 | 0.12 | 0.586 | 1.000 |
| PWY-2942 | L lysine biosynthesis III | -0.23 | 0.11 | 0.038 | **0.138** | -0.06 | 0.12 | 0.587 | 1.000 |
| PWY-7616 | methanol oxidation to carbon dioxide | 0.44 | 0.27 | 0.107 | **0.250** | 0.16 | 0.30 | 0.588 | 1.000 |
| PWY-6317 | galactose degradation I Leloir pathway | -0.24 | 0.11 | 0.030 | **0.127** | -0.06 | 0.12 | 0.598 | 1.000 |
| GLCMANNANAUT-PWY | superpathway of N acetylglucosamine N acetylmannosamine and N acetylneuraminate degradation | -0.16 | 0.09 | 0.084 | **0.220** | -0.05 | 0.10 | 0.602 | 1.000 |
| PYRIDNUCSYN-PWY | NAD biosynthesis I from aspartate | -0.23 | 0.10 | 0.026 | **0.121** | -0.06 | 0.11 | 0.603 | 1.000 |
| PWY66-422 | D galactose degradation V Leloir pathway | -0.25 | 0.11 | 0.026 | **0.123** | -0.06 | 0.12 | 0.614 | 1.000 |
| PWY-7187 | pyrimidine deoxyribonucleotides de novo biosynthesis II | -0.22 | 0.10 | 0.025 | **0.121** | -0.05 | 0.10 | 0.617 | 1.000 |
| PWY0-162 | superpathway of pyrimidine ribonucleotides de novo biosynthesis | -0.18 | 0.09 | 0.056 | **0.176** | -0.05 | 0.10 | 0.620 | 1.000 |
| REDCITCYC | TCA cycle VIII helicobacter | 0.36 | 0.21 | 0.092 | **0.227** | 0.12 | 0.24 | 0.622 | 1.000 |
| PWY-3001 | superpathway of L isoleucine biosynthesis I | -0.22 | 0.10 | 0.025 | **0.121** | -0.05 | 0.11 | 0.626 | 1.000 |
| PWY-6471 | peptidoglycan biosynthesis IV Enterococcus faecium | -0.31 | 0.14 | 0.031 | **0.127** | -0.07 | 0.16 | 0.638 | 1.000 |
| ENTBACSYN-PWY | enterobactin biosynthesis | 0.94 | 0.48 | 0.051 | **0.167** | 0.24 | 0.52 | 0.646 | 1.000 |
| PWY-4041 | gamma glutamyl cycle | -0.13 | 0.08 | 0.102 | **0.239** | -0.04 | 0.09 | 0.648 | 1.000 |
| ANAEROFRUCAT-PWY | homolactic fermentation | -0.17 | 0.09 | 0.056 | **0.176** | -0.04 | 0.10 | 0.653 | 1.000 |
| ASPASN-PWY | superpathway of L aspartate and L asparagine biosynthesis | -0.19 | 0.09 | 0.028 | **0.127** | -0.04 | 0.09 | 0.658 | 1.000 |
| PWY-6608 | guanosine nucleotides degradation III | -0.16 | 0.09 | 0.071 | **0.198** | -0.04 | 0.09 | 0.659 | 1.000 |
| P164-PWY | purine nucleobases degradation I anaerobic | -0.23 | 0.10 | 0.019 | **0.120** | -0.05 | 0.10 | 0.659 | 1.000 |
| PWY-5304 | superpathway of sulfur oxidation Acidianus ambivalens | -0.47 | 0.26 | 0.072 | **0.198** | -0.12 | 0.29 | 0.665 | 1.000 |
| PWY-6936 | seleno amino acid biosynthesis | -0.22 | 0.10 | 0.032 | **0.127** | -0.05 | 0.11 | 0.671 | 1.000 |
| PWY-6527 | stachyose degradation | -0.23 | 0.12 | 0.051 | **0.167** | -0.05 | 0.12 | 0.682 | 1.000 |
| PWY-7211 | superpathway of pyrimidine deoxyribonucleotides de novo biosynthesis | -0.23 | 0.13 | 0.068 | **0.192** | -0.06 | 0.14 | 0.684 | 1.000 |
| OANTIGEN-PWY | O antigen building blocks biosynthesis E coli | -0.25 | 0.11 | 0.027 | **0.124** | -0.05 | 0.12 | 0.704 | 1.000 |
| PWY-5675 | nitrate reduction V assimilatory | 0.54 | 0.31 | 0.080 | **0.216** | 0.13 | 0.34 | 0.710 | 1.000 |
| PWY-5100 | pyruvate fermentation to acetate and lactate II | -0.27 | 0.12 | 0.024 | **0.121** | -0.05 | 0.12 | 0.717 | 1.000 |
| PWY-7220 | adenosine deoxyribonucleotides de novo biosynthesis II | -0.20 | 0.10 | 0.047 | **0.159** | -0.04 | 0.11 | 0.722 | 1.000 |
| PWY-7222 | guanosine deoxyribonucleotides de novo biosynthesis II | -0.20 | 0.10 | 0.047 | **0.159** | -0.04 | 0.11 | 0.722 | 1.000 |
| ANAGLYCOLYSIS-PWY | glycolysis III from glucose | -0.19 | 0.10 | 0.057 | **0.176** | -0.04 | 0.11 | 0.727 | 1.000 |
| THRESYN-PWY | superpathway of L threonine biosynthesis | -0.21 | 0.10 | 0.038 | **0.138** | -0.04 | 0.11 | 0.740 | 1.000 |
| P124-PWY | Bifidobacterium shunt | -0.50 | 0.30 | 0.094 | **0.229** | -0.11 | 0.33 | 0.750 | 1.000 |
| PWY-5855 | ubiquinol 7 biosynthesis prokaryotic | 0.55 | 0.29 | 0.063 | **0.181** | 0.10 | 0.31 | 0.755 | 1.000 |
| PWY-5856 | ubiquinol 9 biosynthesis prokaryotic | 0.55 | 0.29 | 0.063 | **0.181** | 0.10 | 0.31 | 0.755 | 1.000 |
| PWY-5857 | ubiquinol 10 biosynthesis prokaryotic | 0.55 | 0.29 | 0.063 | **0.181** | 0.10 | 0.31 | 0.755 | 1.000 |
| PWY-6708 | ubiquinol 8 biosynthesis prokaryotic | 0.55 | 0.29 | 0.063 | **0.181** | 0.10 | 0.31 | 0.755 | 1.000 |
| PWY-6353 | purine nucleotides degradation II aerobic | -0.14 | 0.09 | 0.096 | **0.231** | -0.03 | 0.09 | 0.768 | 1.000 |
| PWY-5920 | superpathway of heme biosynthesis from glycine | 0.55 | 0.31 | 0.073 | **0.198** | 0.10 | 0.34 | 0.769 | 1.000 |
| SER-GLYSYN-PWY | superpathway of L serine and glycine biosynthesis I | -0.20 | 0.10 | 0.053 | **0.168** | -0.03 | 0.11 | 0.797 | 1.000 |
| PRPP-PWY | superpathway of histidine purine and pyrimidine biosynthesis | -0.15 | 0.08 | 0.061 | **0.181** | -0.02 | 0.09 | 0.813 | 1.000 |
| GLYCOLYSIS-TCA-GLYOX-BYPASS | superpathway of glycolysis pyruvate dehydrogenase TCA and glyoxylate bypass | 0.60 | 0.35 | 0.085 | **0.220** | 0.09 | 0.38 | 0.824 | 1.000 |
| NONOXIPENT-PWY | pentose phosphate pathway non oxidative branch | -0.19 | 0.09 | 0.040 | **0.141** | -0.02 | 0.10 | 0.832 | 1.000 |
| KDO-NAGLIPASYN-PWY | superpathway of Kdo 2 lipid A biosynthesis | 0.56 | 0.31 | 0.073 | **0.198** | -0.07 | 0.33 | 0.839 | 1.000 |
| GOLPDLCAT-PWY | superpathway of glycerol degradation to 1 3 propanediol | -0.23 | 0.13 | 0.096 | **0.231** | -0.02 | 0.15 | 0.873 | 1.000 |
| TEICHOICACID-PWY | teichoic acid poly glycerol biosynthesis | -0.21 | 0.13 | 0.097 | **0.231** | -0.02 | 0.14 | 0.885 | 1.000 |
| TCA-GLYOX-BYPASS | superpathway of glyoxylate bypass and TCA | 0.56 | 0.33 | 0.092 | **0.227** | 0.04 | 0.36 | 0.905 | 1.000 |
| UBISYN-PWY | superpathway of ubiquinol 8 biosynthesis prokaryotic | 0.51 | 0.30 | 0.097 | **0.231** | 0.04 | 0.33 | 0.905 | 1.000 |
| METH-ACETATE-PWY | methanogenesis from acetate | -0.37 | 0.20 | 0.068 | **0.193** | -0.01 | 0.22 | 0.951 | 1.000 |
| AST-PWY | L arginine degradation II AST pathway | 0.60 | 0.35 | 0.085 | **0.220** | 0.00 | 0.37 | 0.999 | 1.000 |
| Coef., MaAsLin2 coefficient (positive = higher in poor outcome); SE, standard error; q, FDR-adjusted p-value. Bold: q < 0.25. | | | | | | | | | |
